# Beyond importance scores: A simple forest-weighted diagnostic framework for classifying response modes, dispersion, and directed dependencies

**DOI:** 10.64898/2026.12.17.774731

**Authors:** Shigeki Kishi

## Abstract

In multivariate tabular data, diagnosing whether individual predictors affect a response through monotonic shifts, nonlinear curves, heteroscedastic dispersion, or pure noise remains challenging. Here, I introduce a nonparametric diagnostic framework comprising four rank-based metrics (*T_n_*, *S_n_*, Spread *T_n_*, and Spread *S_n_*) derived from sample-similarity forest weights extracted from generalized random forests. These metrics distinguish changes in response values from changes in variance without parametric assumptions, while the conditional dependence statistic (*T_n_*), paired with an analytical threshold, enables surrogate-free reconstruction of directed conditional-dependence networks. Across synthetic benchmarks, US lake water-quality records, and a cardiovascular cohort, this framework separates threshold-driven level shifts in response values from variance-dominated covariates. Notably, conditional network analysis reveals that serum uric acid exerts minimal direct forcing on cardiovascular risk accumulation once metabolic and renal covariates are accounted for. Overall, this scalable, model-free pipeline provides a unified tool for structural diagnosis in observational systems.

**Highlights:**

- Four rank-based metrics were invented based on forest weights
- Those rank-based metrics assess nonlinearity and dispersion
- Surrogate-free F-CODEC prunes indirect links to recover conditional directed graphs
- Cross-domain validation reveals dependency networks in lake ecosystems and cardiovascular risk

**In brief:** A unified forest-weighted framework diagnoses whether predictors shape response curves, drive heteroscedastic dispersion, or represent noise, and extends conditional dependence to estimate directed dependency graphs without surrogate resampling.

## INTRODUCTION

The growing availability of rich observational and experimental datasets across environmental, biomedical, and other scientific disciplines has expanded opportunities for quantitative data analysis. Modern statistical and machine-learning models can capture complex patterns within such data and achieve high predictive accuracy^1,2^.

However, strong predictive performance alone does not reveal how individual predictors relate to a response variable^3,4^. Beyond prediction, central goals of scientific data analysis are to uncover underlying mechanisms and identify the primary factors driving a system^5^. Yet, extracting clear and interpretable structure from multivariate data remains challenging^6,7^. This difficulty becomes particularly acute when multiple predictors interact or operate alongside unobserved background factors, as correlations and interactions among covariates can obscure both the system’s underlying structure and its key drivers^8^.

Variable-importance scores and post-hoc interpretation methods provide valuable ways to rank features, yet they address qualitative diagnosis only partially. A canonical example is permutation feature importance (PFI), which quantifies the drop in predictive accuracy when a single predictor is permuted; larger accuracy degradation is interpreted as greater predictor importance ^9^. Although PFI reflects overall predictive relevance, it does not indicate whether an effect on response values is linear or nonlinear, nor whether an effect on response variability is linear or nonlinear ^9–11^. Furthermore, when predictors are correlated, estimated importance scores become difficult to interpret because they depend on co-varying features ^10,11^. Shapley additive explanations (SHAP) can help reveal nonlinear response patterns ^12^, yet they do not directly characterize dispersion or its nonlinearity, nor do they isolate a predictor’s independent effect from the influence of other covariates ^12,13^.

The nonparametric conditional dependence coefficient (CODEC) was introduced to select relevant predictor variables ^14^. This rank-based measure aggregates rank discrepancies between response values and predictions obtained from conditioning covariates alone versus from both the focal predictor and conditioning covariates, thereby quantifying information gain about a response after accounting for other variables, regardless of whether the relationship is linear or nonlinear ^14^. However, because CODEC can be sensitive to noise^15^, I developed F-CODEC ^16^, which averages predicted ranks using weighted neighbor samples. To identify informative neighbors, F-CODEC relies on forest weights from generalized random forests ^17,18^, where each weight captures sample similarity adjusted for leaf occupancy (the number of samples sharing a terminal leaf). Using forest weights helps mitigate the curse of dimensionality when searching for neighbors in a high-dimensional covariate or state space compared with raw Euclidean distance ^19,20^. Although F-CODEC ranks the strength of conditional dependence (information gain) across predictors in time-series and tabular datasets, it does not distinguish linear from nonlinear effects on response values, nor does it separate effects on response values from effects on variance ^16^.

To address these limitations, I introduce a unified diagnostic framework comprising four rank-based metrics (*T_n_*, *S_n_*, Spread *T_n_*, and Spread *S_n_*) built on generalized random forest weights ^17^ to characterize predictor-response relationships across response levels and dispersion. Evaluated conditionally on remaining covariates, *T_n_* captures general (both monotonic and nonlinear) dependence on response values through forest-weight neighborhood structure, whereas *S_n_* focuses on monotonic rank-based association after accounting for conditioning covariates, enabling contrast between monotonic and non-monotonic or nonlinear patterns. Extending this logic to dispersion by evaluating deviations around the conditional response level, Spread *T_n_* and Spread *S_n_* assess general and monotonic relationships with response variability, respectively, allowing researchers to separate shifts in response values from changes in dispersion.

In this study, I evaluate the proposed diagnostic framework across synthetic benchmarks and two empirical datasets. First, I analyze controlled synthetic benchmarks representing canonical response-level and dispersion patterns to examine how accurately the four rank-based metrics recover known structures and separate co-occurring effects when multiple predictors act simultaneously. Next, I apply the framework to two real-world datasets: a lake water-quality dataset recording chlorophyll-a concentrations alongside watershed and climatic variables ^21,22^ and a clinical cohort dataset recording cardiovascular risk counts (defined by hypertension, hyperglycemia, and dyslipidemia) together with metabolic and renal covariates ^23,24^. Furthermore, because the conditional dependence statistic (*T_n_*) in F-CODEC quantifies directional information gain among interacting variables ^16^, I reconstruct multivariate directed conditional-dependence networks across all variables in both empirical datasets. Together, these analyses aim to illustrate how mode-specific diagnostics and conditional network reconstruction complement each other to reveal distinct structural regimes across environmental and clinical systems.

## RESULTS

### 1. Synthetic Data diagnosed by four metrics

Among the four rank-based metrics grounded in forest similarity weights, Tn and Sn capture response location and structure (value-sensitive), whereas Spread Tn and Spread Sn capture changes in response spread (variance-sensitive). To test whether these four metrics perform as expected, I generated five synthetic datasets. In those datasets, the relationship between a predictor, X, and a response variable, Y, followed one of five regimes: linear (Linear), quadratic curve (Curve), dispersion (Spread), heteroscedastic dispersion (Butterfly), and noise (Noise) (Figure 1).

**Figure 1.**
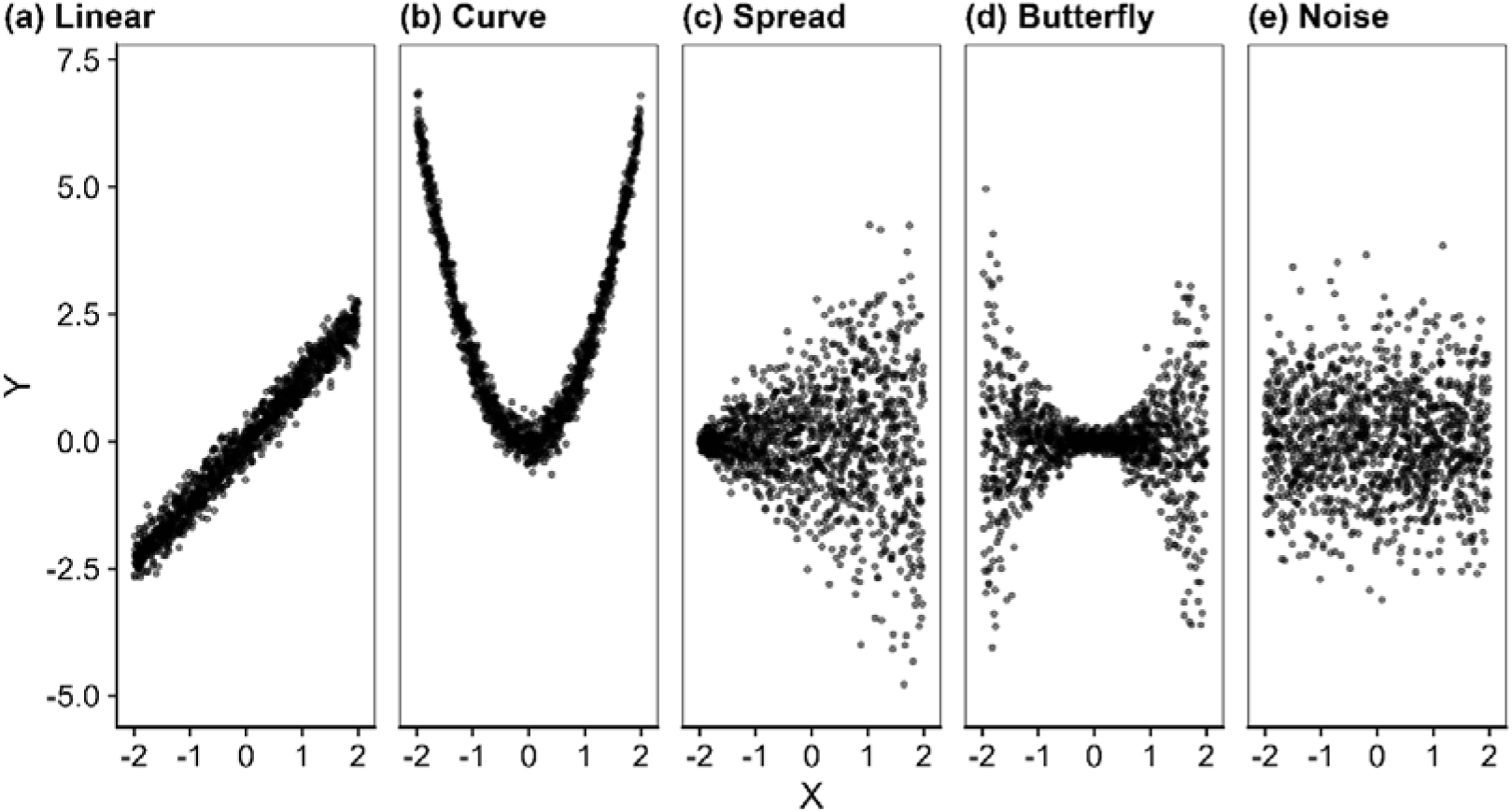
Canonical synthetic predictor-response regimes used to evaluate the four diagnostic metrics. Scatterplots show simulated observations (*n* = 1,200, *X* ∼ Uniform[-2, 2]) across five synthetic regimes: (a) Linear (*Y* = 1.2*X* + *ε*, *ε* ∼ *N*(0, 0.25^2^)), (b) Curve (*Y* = 1.6*X*^2^ + *ε*, *ε* ∼ *N*(0, 0.25^2^)), (c) Spread (*Y* = sigma(*X*) * *ε* with monotonically increasing standard deviation sigma(*X*) = 0.10 + 1.80(*X* + 2)/4, *ε* ∼ *N*(0, 1)), (d) Butterfly (*Y* = sigma(*X*) * *ε* with symmetric U-shaped standard deviation sigma(*X*) = 0.10 + 1.80(*X*/2)^2^, *ε* ∼ *N*(0, 1)), and (e) Noise (*Y* = *ε*, *ε* ∼ *N*(0, 1)).

*T_n_* was high in Linear (0.833, *p* < 0.001) and Curve (0.832, *p* < 0.001), and *S_n_* was high in Linear (0.985, *p* < 0.001), whereas *S_n_* was non-significant in Curve (0.008, *p* = 0.777), Spread (0.000, *p* = 0.997), Butterfly (0.010, *p* = 0.735), and Noise (0.017, *p* = 0.561), and *T_n_* was small or non-significant in Spread (0.049, *p* < 0.01), Butterfly (0.075, *p* < 0.001), and Noise (0.002, *p* = 0.467) (Figure 2a). Spread *T_n_* was high and significant in Spread (0.213, *p* < 0.001) and Butterfly (0.297, *p* < 0.001), whereas it was non-significant in Linear (0.007, *p* = 0.344), Curve (0.006, *p* = 0.379), and Noise (0.001, *p* = 0.482) (Figure 2b). Meanwhile, Spread *S_n_* was high and significant in Spread (0.553, *p* < 0.001), and non-significant in Linear (0.047, *p* = 0.105), Curve (0.018, *p* = 0.536), Butterfly (0.014, *p* = 0.628), and Noise (0.010, *p* = 0.742) (Figure 2b).

**Figure 2.**
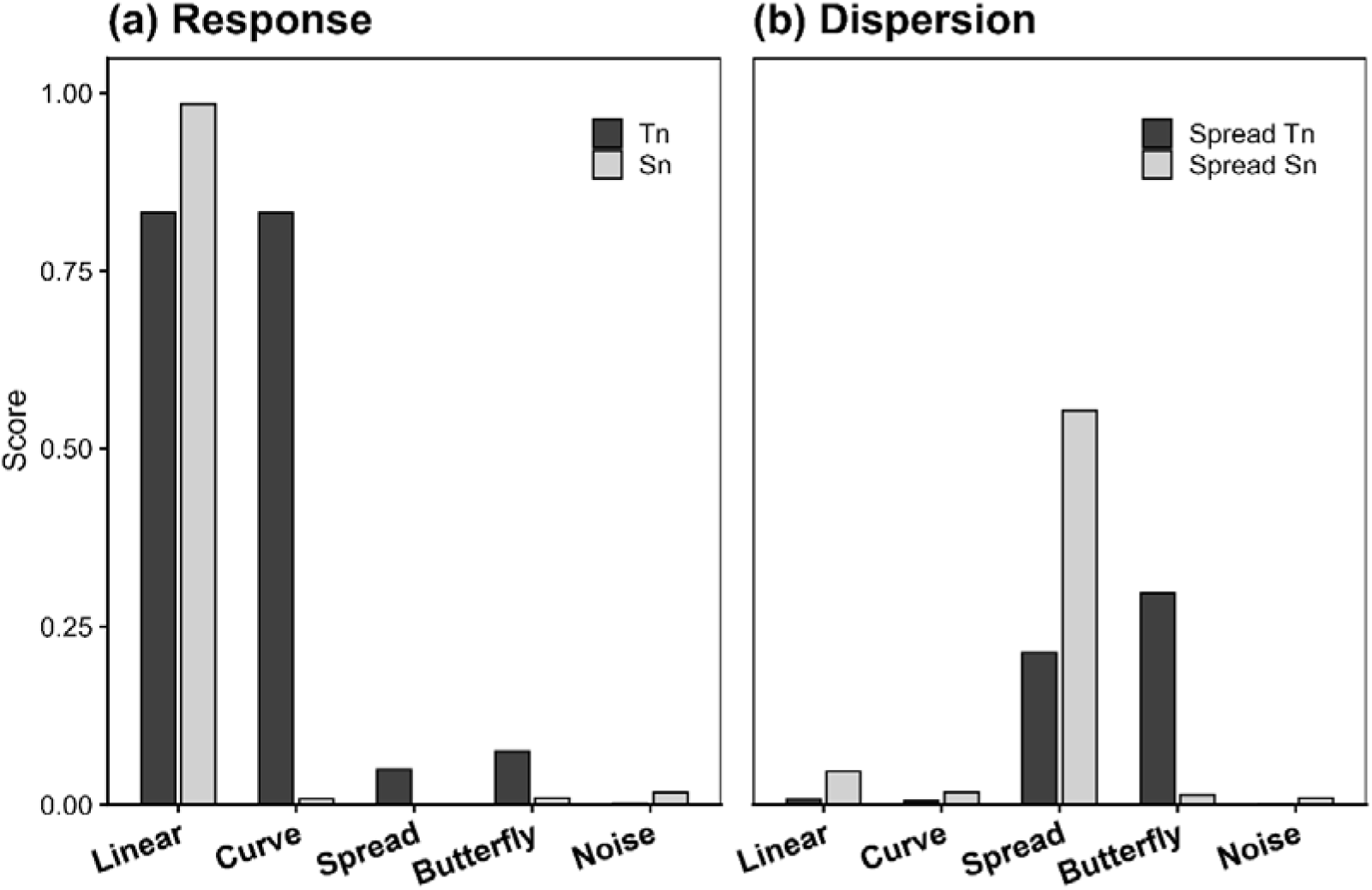
Diagnostic profiles of the four forest-weighted metrics across single-predictor synthetic benchmarks. (a) Response-level statistics (*T_n_*, dark gray; *S_n_*, light gray) and (b) dispersion-based statistics (Spread *T_n_*, dark gray; Spread *S_n_*, light gray) evaluated across the five synthetic datasets shown in Figure 1 (*n* = 1,200 per regime; 200 trees, minimum node size 15, top 20% sparse forest weights). *T_n_* captures both monotonic (Linear) and symmetric non-monotonic (Curve) shifts in response level, whereas *S_n_* responds selectively to monotonic association (Linear). Similarly, Spread *T_n_* detects both monotonic (Spread) and symmetric (Butterfly) heteroscedasticity, whereas Spread *S_n_* responds primarily to monotonic changes in dispersion (Spread).

Next, I examined whether the four metrics identify each of two predictors mixed in synthetic datasets according to its original setting. For X1 (Linear) paired with X2 (Spread) (Figure 3a, b), X1 showed high *T_n_* (0.443, *p* < 0.001) and *S_n_* (0.768, *p* < 0.001) with non-significant Spread *T_n_* (0.000, *p* = 0.500) and Spread *S_n_* (0.003, *p* = 0.906), whereas X2 showed high Spread *S_n_* (0.473, *p* < 0.001), significant Spread *T_n_* (0.152, *p* < 0.001), and small *T_n_* (0.053, *p* < 0.001) with non-significant *S_n_* (0.015, *p* = 0.599). For X1 (Linear) paired with X2 (U-turn) (Figure 3c, d), X1 exhibited high *T_n_*(0.654, *p* < 0.001) and *S_n_* (0.955, *p* < 0.001) with non-significant Spread *T_n_* (0.014, *p* = 0.216) and Spread *S_n_* (0.033, *p* = 0.260), while X2 showed a high *T_n_* value (0.740, *p* < 0.001), significant Spread *T_n_* (0.066, *p* < 0.001), and non-significant *S_n_* (0.023, *p* = 0.427) and Spread *S_n_* (0.008, *p* = 0.782). For X1 (Spread) paired with X2 (U-turn) (Figure 3e, f), X1 showed high Spread *S_n_* (0.494, *p* < 0.001) and significant Spread *T_n_*(0.166, *p* < 0.001) with non-significant *T_n_* (0.026, *p* = 0.0786) and *S_n_* (0.015, *p* = 0.615), whereas X2 showed high *T_n_* (0.522, *p* < 0.001) with non-significant *S_n_* (0.007, *p* = 0.821), Spread *T_n_* (0.000, *p* = 0.500), and Spread *S_n_* (0.011, *p* = 0.712). For X1 (Linear) paired with X2 (Noise) (Figure 3g, h), X1 showed high *T_n_* (0.734, *p* < 0.001) and *S_n_* (0.933, *p* < 0.001) with non-significant Spread *T_n_* (0.009, *p* = 0.313) and Spread *S_n_* (0.025, *p* = 0.395), while all four scores for X2 remained non-significant (*T_n_* = 0.000, *p* = 0.500; *S_n_* = 0.035, *p* = 0.232; Spread *T_n_* = 0.000, *p* = 0.490; Spread *S_n_* = 0.002, *p* = 0.945).

**Figure 3.**
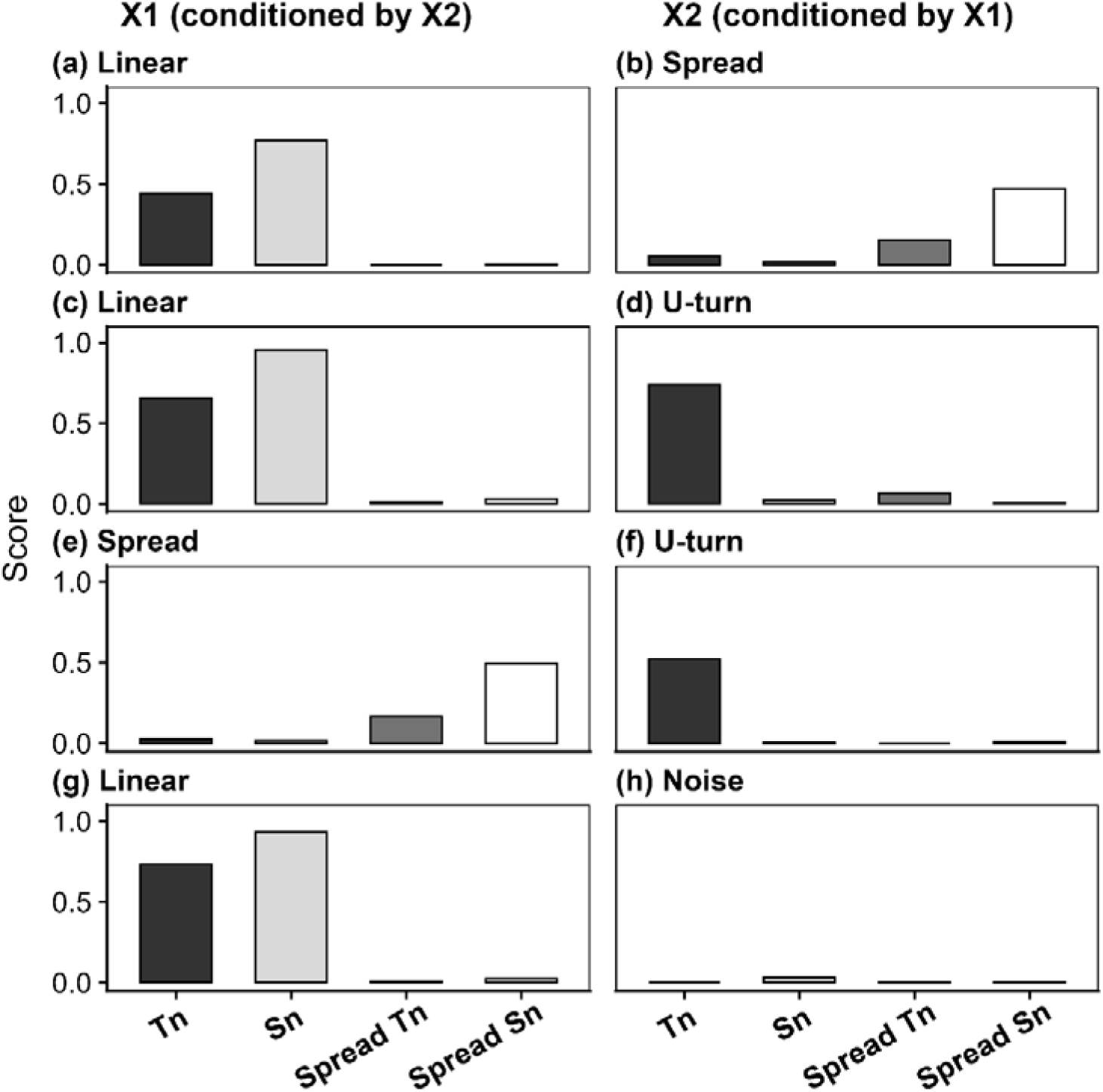
Conditional recovery of mixed response modes in two-predictor synthetic datasets. Bar plots display the four conditional diagnostic scores (_Tn_, _Sn_, Spread _Tn_, and Spread _Sn_) for predictor *X1* conditioned on *X2* (left column) and predictor *X2* conditioned on *X1* (right column) across four bivariate combinations: (a, b) Linear *X1* paired with Spread *X2*; (c, d) Linear *X1* paired with quadratic U-turn *X2*; (e, f) Spread *X1* paired with quadratic U-turn *X2*; and (g, h) Linear *X1* paired with pure Noise *X2*. Each metric retains its characteristic mode-specific sensitivity under multivariate conditioning.

### 2. Lake Water-Quality Data

I applied the four-metric diagnostic framework and F-CODEC conditional network analysis to a publicly available lake water-quality dataset derived from U.S. EPA National Lakes Assessment (NLA) and related records ^22^ (dataset download site, URL: https://catalog.data.gov/dataset/estimates-of-lake-nitrogen-phosphorus-and-chlorophyll-a-concentrations-to-characterize-har), using log-transformed chlorophyll-a concentration (LCA; original column: logchl_A) as the primary response. The dataset records watershed, hydrological, climatic, and nutrient-related explanatory variables, including watershed total input (TotalInput; original: Total Input), watershed agricultural soil erodibility (AgSoilErod; original: AgKffactWs), mean annual land surface temperature (LST; original: LST_YrMean), nutrient and agricultural load indicator (NAPI), watershed forest and wetland cover (ForestWet; original: PctWdWet2011Ws), and atmospheric phosphorus deposition (AtmoPdep; original: Atmo_Pdep_2002), alongside LCA observations.

Evaluating the four conditional metrics for each of the six representative predictors with respect to LCA (conditioning on the remaining five predictors in each case) separated level-associated signals from dispersion-associated signals (Figure 4). Specifically, conditional *T_n_* with respect to LCA was significant only for LST (0.050, *p* < 0.001), whereas TotalInput (0.000, *p* = 0.500), AgSoilErod (0.013, *p* = 0.140), NAPI (0.000, *p* = 0.500), ForestWet (0.007, *p* = 0.296), and AtmoPdep (0.006, *p* = 0.323) were non-significant. In contrast, conditional *S_n_* was significant for LST (0.212, *p* < 0.001), ForestWet (0.122, *p* < 0.001), AgSoilErod (0.091, *p* < 0.001), TotalInput (0.070, *p* < 0.01), and AtmoPdep (0.065, *p* < 0.01), while NAPI (0.003, *p* = 0.878) was non-significant. For dispersion, LST showed significant Spread *T_n_* (0.028, *p* = 0.024) and Spread *S_n_* (0.139, *p* < 0.001), whereas TotalInput (Spread *T_n_* = 0.001, *p* = 0.474; Spread *S_n_* = 0.002, *p* = 0.933), AgSoilErod (Spread *T_n_* = 0.005, *p* = 0.349; Spread *S_n_* = 0.026, *p* = 0.251), NAPI (Spread *T_n_* = 0.004, *p* = 0.397; Spread *S_n_* = 0.010, *p* = 0.640), ForestWet (Spread *T_n_* = 0.000, *p* = 0.500; Spread *S_n_* = 0.012, *p* = 0.603), and AtmoPdep (Spread *T_n_*= 0.000, *p* = 0.500; Spread *S_n_* = 0.038, *p* = 0.089) were non-significant.

**Figure 4.**
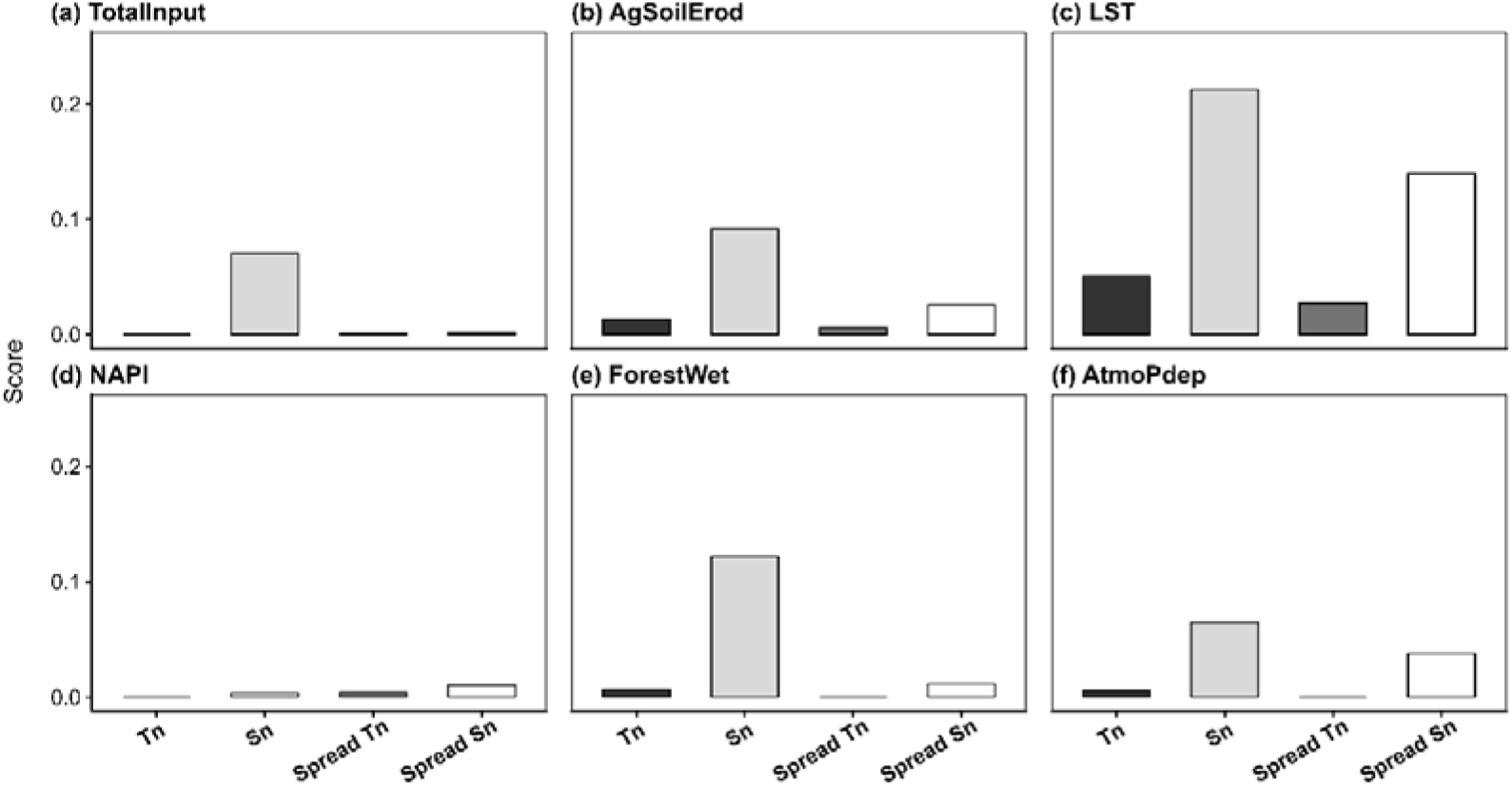
Conditional diagnostic scores for six watershed and climatic predictors of lake chlorophyll-a concentration (LCA). Bars show conditional *T_n_*, *S_n_*, Spread *T_n_*, and Spread *S_n_* for each predictor conditioned on the remaining five predictors in the U.S. lake water-quality dataset (*n* = 2,000 randomly sampled lakes): (a) TotalInput, (b) AgSoilErod, (c) LST, (d) NAPI, (e) ForestWet, and (f) AtmoPdep. Only LST exhibits statistically significant conditional dependence across all four level and dispersion metrics (*p* < 0.05).

Inspecting the scatterplots overlaid with forest-estimated response curves and dispersion bands (Figure 5) clarified the shapes underlying these conditional metrics. Across the six predictors, LCA exhibited gradual or nonlinear increases along watershed and thermal gradients (such as TotalInput, AgSoilErod, and LST) reflecting multi-factor interactions and residual variability in natural lake systems.

**Figure 5.**
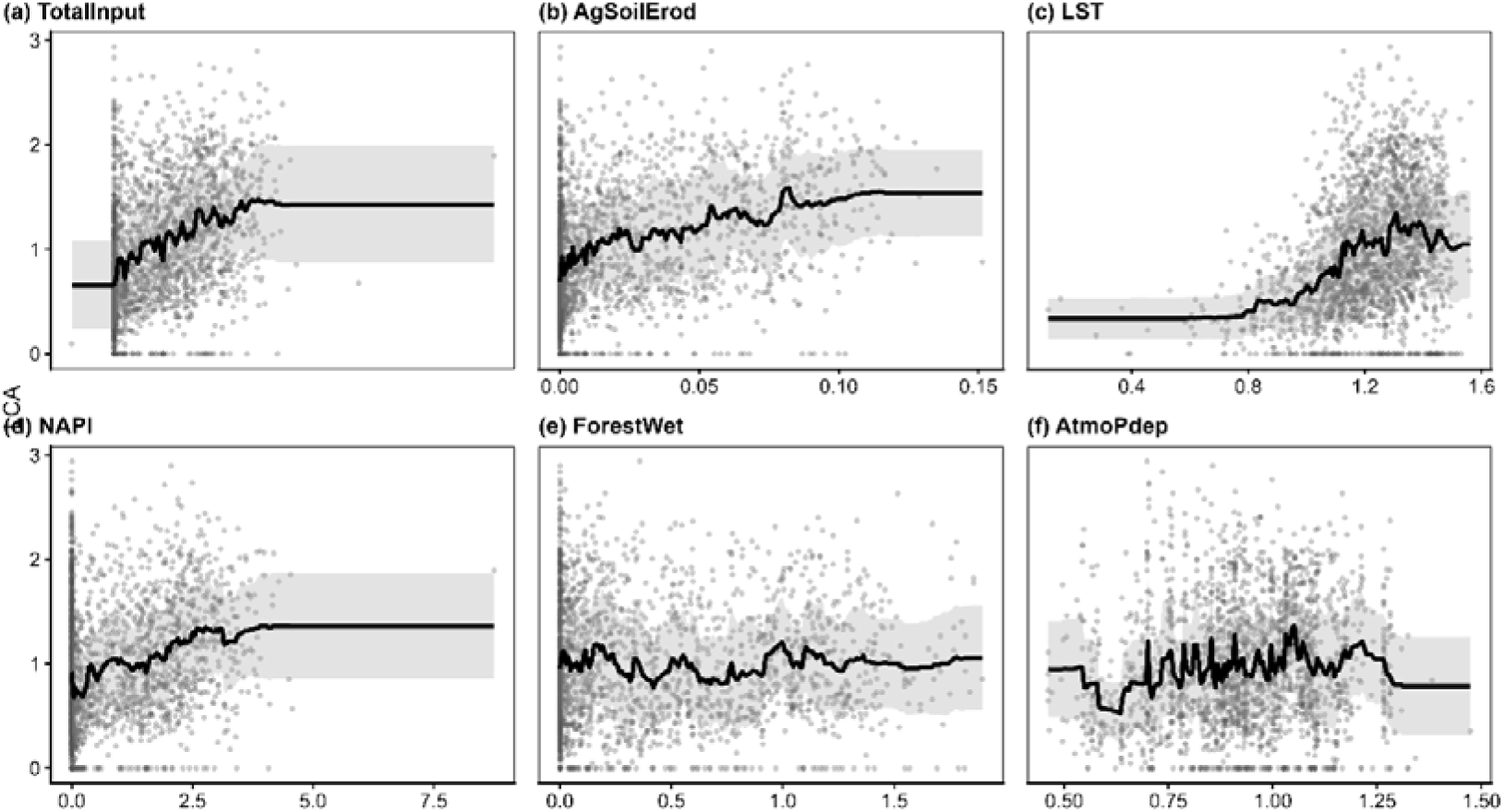
Forest-estimated response curves and dispersion bands for lake chlorophyll-a concentration (LCA). Scatterplots show observed log-transformed chlorophyll-a concentrations (LCA, *n* = 2,000) plotted against (a) TotalInput, (b) AgSoilErod, (c) LST, (d) NAPI, (e) ForestWet, and (f) AtmoPdep. Solid black curves indicate forest-weighted conditional response trajectories, and shaded gray bands denote forest-estimated conditional dispersion envelopes, illustrating gradual nonlinear increases alongside substantial vertical scatter across environmental gradients.

To examine multivariate dependencies across all seven variables simultaneously, I estimated the conditional F-CODEC matrix and directed conditional-dependence network for TotalInput, AgSoilErod, LST, NAPI, ForestWet, AtmoPdep, and LCA (Figure 6). The F-CODEC matrix revealed pronounced conditional dependence among watershed and land-use/load variables—including strong pairwise directional Tn values between TotalInput and NAPI (0.32 from TotalInput to NAPI; 0.28 from NAPI to TotalInput), between TotalInput and AgSoilErod (0.37 in both directions), and from NAPI to AgSoilErod (0.15). In contrast, direct conditional *T_n_* values pointing into LCA after conditioning on all other variables were small (0.04 from LST to LCA and ≤ 0.01 for the other predictors) (Figure 6), indicating that environmental drivers influence lake chlorophyll levels largely through interconnected watershed and thermal pathways rather than a single dominant direct edge in the full conditional network.

**Figure 6.**
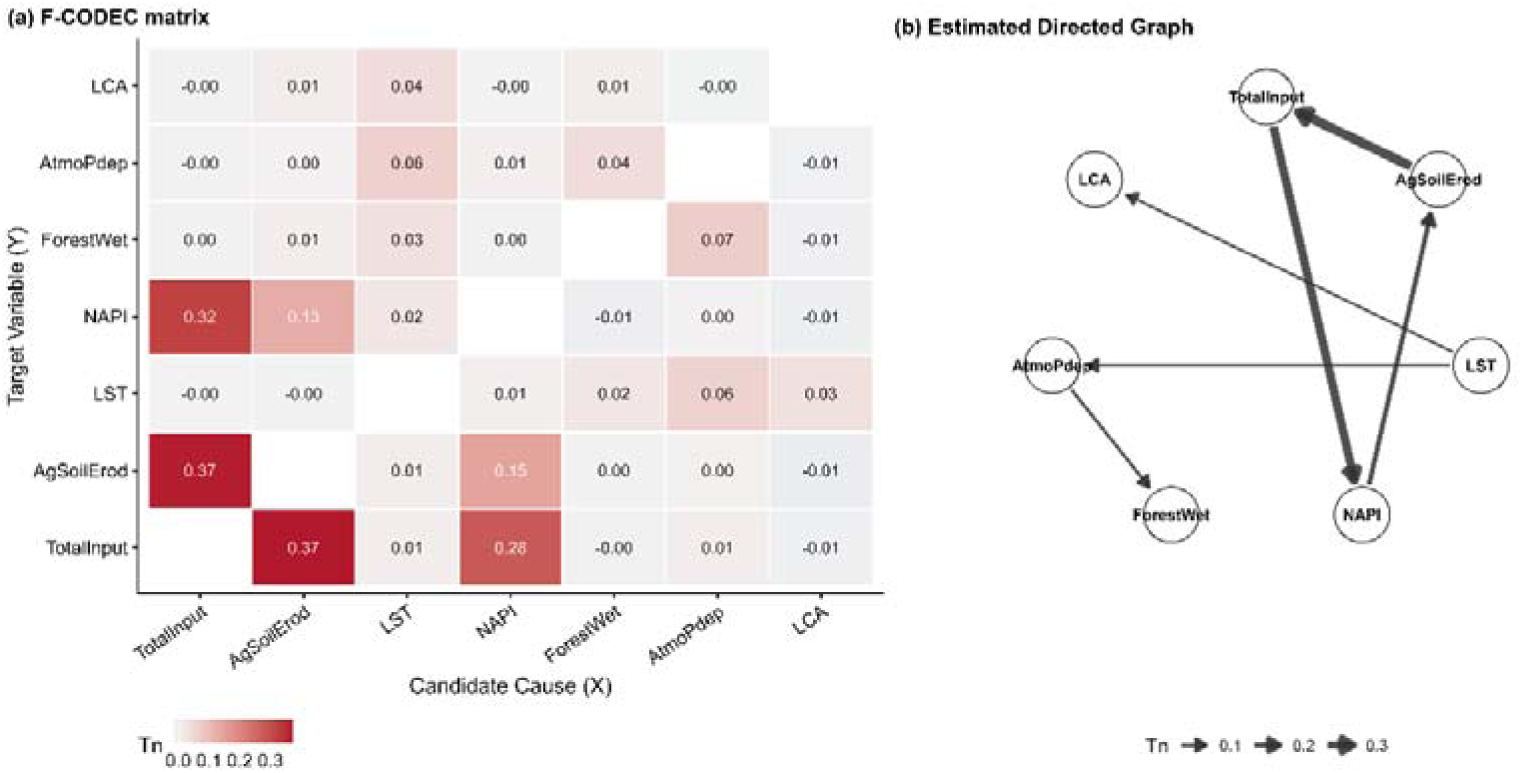
Multivariate F-CODEC matrix and directed conditional-dependence network for the lake water-quality dataset. (a) Pairwise conditional F-CODEC (*T_n_*) matrix across seven variables (TotalInput, AgSoilErod, LST, NAPI, ForestWet, AtmoPdep, and LCA; *n* = 2,000, 400 trees), where each cell quantifies the additional conditional dependence of target *Y* (rows) on candidate predictor *X* (columns) after conditioning on the remaining five variables. (b) Estimated directed conditional-dependence network retaining edges that pass Bonferroni-corrected significance (_α_ = 0.05) and reciprocal-edge pruning (retaining the stronger direction when both directions are significant). Arrow width scales with *T_n_*, highlighting strong mutual coupling among watershed nutrient and soil variables (TotalInput, NAPI, and AgSoilErod) and a weaker direct conditional link from LST to LCA (*T_n_* = 0.04).

### 3. Cardiovascular Disease Risk Cohort Data

I applied the four-metric diagnostic framework and F-CODEC conditional network analysis to a longitudinal cardiovascular risk cohort dataset (SUA_CVDs_risk_factors.csv) ^23,24^, using the latest record per individual and defining the response variable (CVD risk count, 0 to 3) as the number of diagnosed risk conditions among hypertension, hyperglycemia, and dyslipidemia. Six representative predictors—systolic blood pressure (SBP), fasting blood glucose (FBG), total cholesterol (TC), diastolic blood pressure (DBP), body mass index (BMI), and age (Age)—were evaluated conditionally on the remaining five predictors in each case (Figure 7).

**Figure 7.**
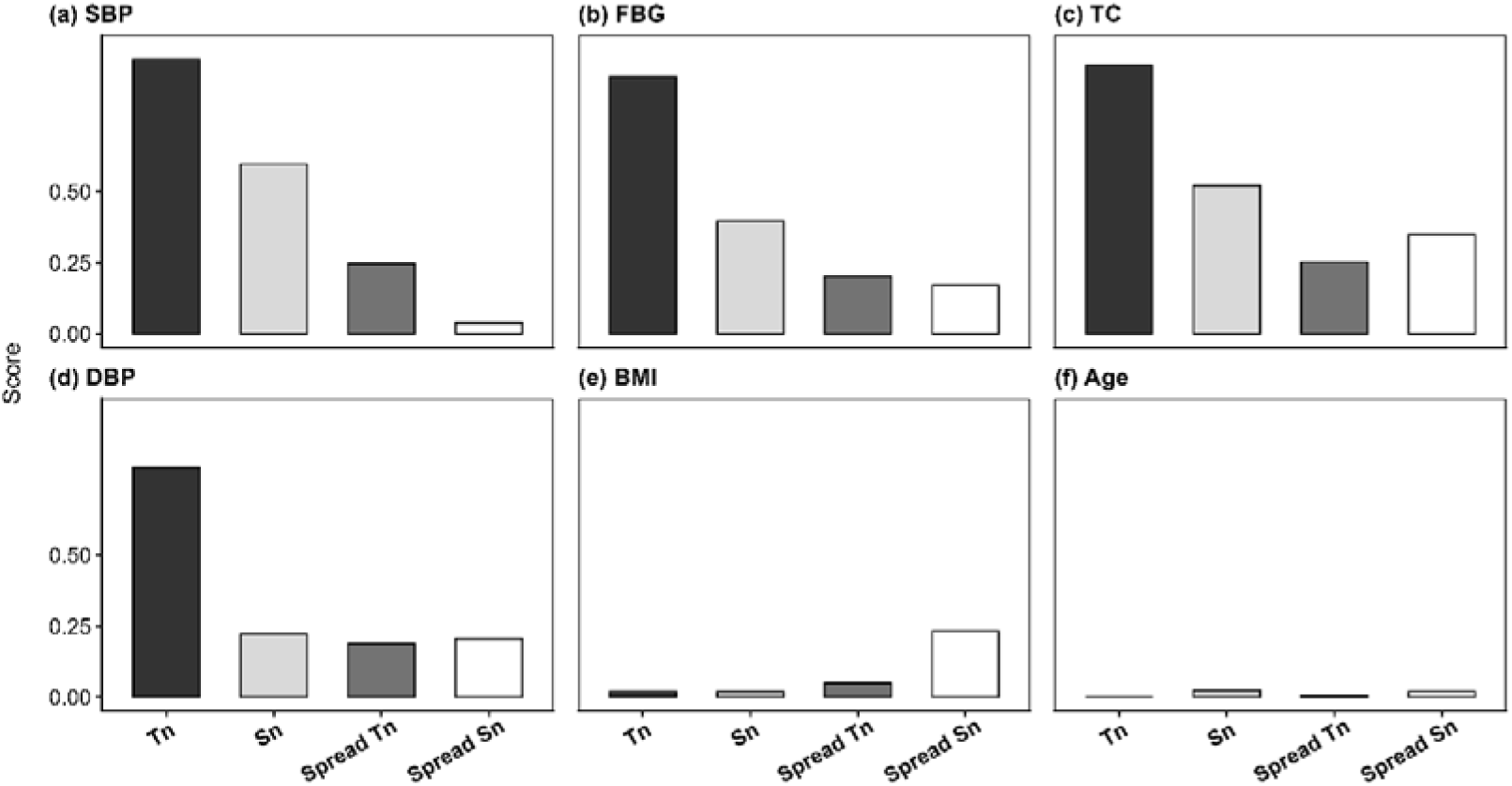
Conditional diagnostic scores for six clinical and demographic predictors of cardiovascular disease (CVD) risk count. Bars display conditional *T_n_*, *S_n_*, Spread *T_n_*, and Spread *S_n_* with respect to the composite CVD risk count (0 to 3, defined as the sum of diagnosed hypertension, hyperglycemia, and dyslipidemia) for each predictor conditioned on the remaining five predictors in the southeastern China cohort (*n* = 3,000 individuals): (a) systolic blood pressure (SBP), (b) fasting blood glucose (FBG), (c) total cholesterol (TC), (d) diastolic blood pressure (DBP), (e) body mass index (BMI), and (f) Age. Core diagnostic parameters (SBP, FBG, TC, and DBP) exhibit high *T_n_* and *S_n_* values (*p* < 0.001), BMI shows weak level dependence (*T_n_* = 0.021) coupled with significant monotonic dispersion (Spread *S_n_* = 0.234, *p* < 0.001), and Age is non-significant across all four metrics.

Conditional *T_n_* and *S_n_* with respect to CVD risk count were highest and highly significant (*p* < 0.001) for SBP (*T_n_* = 0.965, *p* < 0.001; *S_n_* = 0.596, *p* < 0.001), TC (*T_n_* = 0.945, *p* < 0.001; *S_n_*= 0.522, *p* < 0.001), FBG (*T_n_* = 0.904, *p* < 0.001; *S_n_* = 0.397, *p* < 0.001), and DBP (*T_n_* = 0.809, *p* < 0.001; *S_n_* = 0.222, *p* < 0.001), reflecting the direct link between these clinical parameters and the diagnostic criteria of the composite risk score. For BMI, conditional *T_n_* was small but significant (0.021, *p* = 0.00958), whereas conditional *S_n_* was non-significant (0.019, *p* = 0.306). For Age, both conditional *T_n_* (0.000, *p* = 0.500) and conditional *S_n_* (0.024, *p* = 0.186) were non-significant. On the dispersion side, Spread *T_n_* was significant for SBP (0.247, *p* < 0.001), TC (0.253, *p* < 0.001), FBG (0.202, *p* < 0.001), DBP (0.188, *p* < 0.001), and BMI (0.049, *p* < 0.001), but non-significant for Age (0.004, *p* = 0.357). Spread *S_n_* was significant for TC (0.349, *p* < 0.001), BMI (0.234, *p* < 0.001), DBP (0.206, *p* < 0.001), FBG (0.171, *p* < 0.001), and SBP (0.038, *p* = 0.0382), while non-significant for Age (0.020, *p* = 0.273).

Visualizing individual observations alongside forest-estimated response curves and dispersion bands (Figure 8) illustrated step-like increases in CVD risk count across thresholds of SBP, FBG, and TC, as well as differences in conditional spread across covariates.

**Figure 8.**
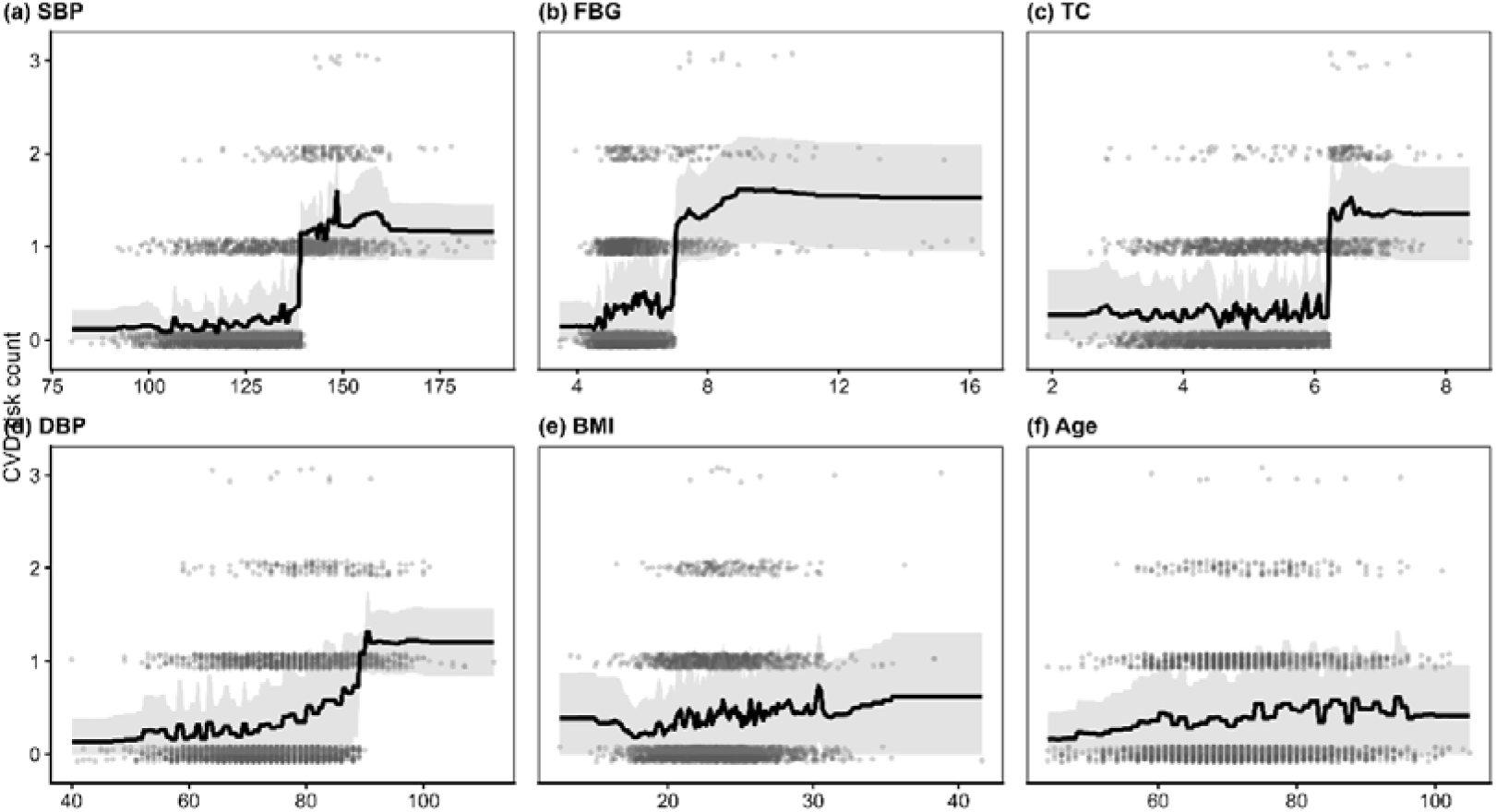
Threshold-driven step responses and conditional dispersion bands for cardiovascular disease (CVD) risk count. Individual observations (*n* = 3,000, vertically jittered around integer counts 0 to 3 for visibility) are overlaid with forest-estimated response curves (solid black lines) and conditional dispersion bands (gray shading) across (a) SBP, (b) FBG, (c) TC, (d) DBP, (e) BMI, and (f) Age. Sharp step-like transitions appear at clinical diagnostic cutoffs for SBP, FBG, TC, and DBP, whereas BMI and Age show comparatively flat mean trajectories with contrasting dispersion envelopes.

Extending the analysis to a multivariate network of 11 variables (Age, sex, BMI, SBP, DBP, FBG, TC, Cr, GFR, UA, and CVD risk count) via F-CODEC produced a directed conditional-dependence network dominated by direct edges into CVD risk count from SBP (*T_n_* = 0.87), TC (*T_n_* = 0.83), FBG (*T_n_*= 0.71), and DBP (*T_n_* = 0.45), alongside physiological links among clinical variables (such as SBP to DBP and TC to FBG) and minimal direct conditional forcing from serum uric acid (UA) onto CVD risk count once metabolic and renal covariates were conditioned on (Figure 9).

**Figure 9.**
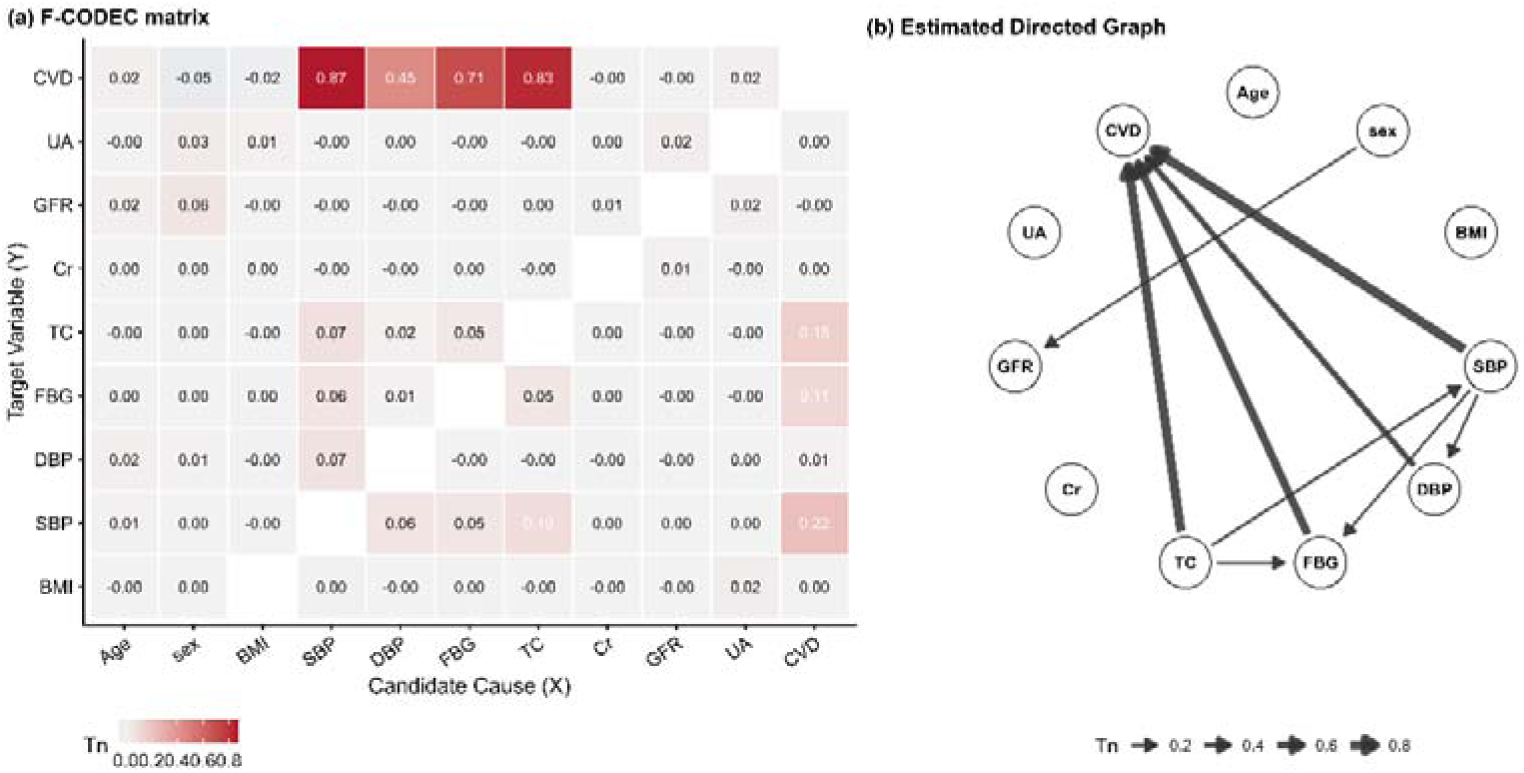
Multivariate F-CODEC matrix and directed conditional-dependence network for the cardiovascular risk cohort. (a) Conditional F-CODEC (*T_n_*) matrix across 11 variables (Age, sex, BMI, SBP, DBP, FBG, TC, Cr, GFR, UA, and CVD risk count; *n* = 2,000, 400 trees), showing the additional conditional dependence of each target *Y* (rows) on candidate predictor *X* (columns) conditioned on all remaining variables. (b) Estimated directed conditional-dependence network after Bonferroni correction (*α* = 0.05), reciprocal-edge pruning, and exclusion of incoming edges to Age and sex. Arrow width scales with *T_n_*. Strong direct edges converge on CVD from SBP (*T_n_* = 0.87), TC (*T_n_* = 0.83), FBG (*T_n_* = 0.71), and DBP (*T_n_* = 0.45), whereas serum uric acid (UA) shows negligible direct conditional forcing on CVD (*T_n_* = 0.02) once metabolic and renal covariates are accounted for.

## DISCUSSION

The present study demonstrates that combining four rank-based metrics with F-CODEC conditional-dependence analysis provides a practical framework for diagnosing how individual predictors are associated with a response, beyond simply quantifying their overall importance ^9–11,14,16^. Across synthetic datasets, the four metrics distinguished several qualitatively different response modes, including monotonic shifts, non-monotonic relationships, monotonic changes in dispersion, and symmetric heteroscedastic patterns. These distinctions were largely preserved when multiple predictors with different response modes were combined, suggesting that the framework can characterize predictor-specific relationships even in multivariate settings.

Applications to lake water-quality and cardiovascular risk datasets further revealed that predictors associated with changes in response values were not necessarily those associated with changes in response dispersion. In addition, F-CODEC networks provided complementary information about the statistical relationships among variables after accounting for other measured covariates ^16^. These results suggest that the proposed framework can serve as an exploratory diagnostic tool for identifying distinct modes of predictor-response association and examining their organization within complex multivariate systems.

The synthetic benchmarks generally supported the intended interpretation of the four metrics, while also revealing several departures from their idealized behavior. *T_n_* responded strongly to both linear and quadratic relationships, whereas *S_n_* was high for linear relationships but nearly zero for symmetric quadratic patterns, consistent with their respective sensitivities to general dependence and monotonic rank association.

Similarly, Spread *T_n_* detected both monotonic and symmetric changes in response dispersion, whereas Spread *S_n_* responded primarily to monotonic dispersion changes. These complementary responses were largely maintained in two-predictor simulations, indicating that the four metrics can retain their diagnostic characteristics when different response modes coexist. Nevertheless, small but statistically significant *T_n_* values were observed in some dispersion-only datasets, and Spread *T_n_* occasionally responded to predictors designed to affect response values rather than dispersion. Such departures may arise from finite-sample estimation, imperfect separation of conditional location and dispersion, or properties of forest-weighted rank estimation. Furthermore, discrepancies between *T_n_* and *S_n_*, including cases in which *S_n_* was significant while *T_n_* was not, may reflect interactions among predictors that are captured differently by the two statistics. However, this explanation remains hypothetical because the present simulations do not isolate interaction effects systematically. These findings indicate that the metrics should be interpreted jointly as complementary diagnostic signals rather than as mutually exclusive classifiers of response mechanisms. In particular, *S_n_* and Spread *S_n_* characterize monotonic rank associations rather than strict linearity on the original measurement scale, and further investigations are needed to establish their behavior under interactions, correlated predictors, and varying noise structures.

The lake water-quality analysis illustrated how the proposed framework can distinguish different modes of environmental association within a complex ecological system. Among the six examined predictors, land surface temperature (LST) exhibited significant *T_n_*, *S_n_*, Spread *T_n_*, and Spread *S_n_* values, suggesting that temperature-related conditions were associated with both chlorophyll-a concentrations and their dispersion. Several watershed-related variables, including total nutrient input indicators, agricultural soil erodibility, forest and wetland cover, and atmospheric phosphorus deposition, also showed significant *S_n_* values despite weak or non-significant *T_n_* values. These findings are broadly consistent with ^21^ who identified nutrient availability, watershed characteristics, and climatic conditions as important determinants of lake chlorophyll-a concentrations across the United States. However, ^21^ found that measured total nitrogen and total phosphorus concentrations were the dominant predictors of chlorophyll-a, whereas the present analysis identified LST as the clearest source of conditional dependence among the selected environmental variables. This apparent discrepancy should not be interpreted as contradictory evidence because the two studies addressed different statistical questions and used different predictor sets. In particular, the present analysis did not include measured lake nitrogen and phosphorus concentrations and instead evaluated the additional information provided by selected watershed and climatic variables after conditioning on the remaining predictors.

Moreover, the F-CODEC network revealed relatively strong dependencies among watershed input and agricultural variables but generally weak conditional dependencies directed toward chlorophyll-a. This pattern is compatible with the interconnected nature of nutrient transport, land use, and climatic influences on lake ecosystems, although the inferred network does not establish the causal pathways linking these factors. The discrepancy between *T_n_* and *S_n_* for several watershed variables may also indicate interactions or heterogeneous conditional relationships that warrant further investigation. Thus, the present results complement the previous findings^21^ by illustrating how environmental predictors may differ in their conditional association modes, even when their independent contributions to chlorophyll-a prediction are relatively small.

The cardiovascular risk analysis provided a contrasting example in which several predictors exhibited exceptionally strong conditional dependence on the response. Systolic blood pressure (SBP), total cholesterol (TC), fasting blood glucose (FBG), and diastolic blood pressure (DBP) showed high *T_n_* values and significant *S_n_* values, accompanied by step-like changes in the cardiovascular risk count. These results are expected because the response was defined as the number of hypertension, hyperglycemia, and dyslipidemia conditions, whose diagnostic criteria directly involve these clinical measurements^23^. Consequently, the strong associations should be interpreted primarily as evidence that the diagnostic framework recognizes known threshold-based structures rather than as independent discoveries about cardiovascular disease mechanisms. Significant spread-related metrics were also observed for several predictors, including BMI, which showed relatively weak dependence in response values but stronger associations with response dispersion. However, because the cardiovascular risk count is a discrete ordinal variable bounded between zero and three, its conditional dispersion is inherently constrained by its mean and the available response categories. Therefore, elevated Spread *T_n_* or Spread *S_n_* values may partly reflect the mathematical structure of the composite outcome rather than independent biological heteroscedasticity. The conditional network analysis (Figure 9) further indicated that serum uric acid (UA) contributed little additional information about the composite risk count after accounting for metabolic and renal covariates. At first glance, this differs from^23^, who reported positive associations between serum uric acid and dyslipidemia in both sexes and between uric acid and hypertension or hyperglycemia predominantly in women. However, these findings are not necessarily inconsistent. The previous study^23^ evaluated associations between uric acid and individual cardiovascular risk factors, whereas the present network analysis examined the additional information provided by uric acid about a composite outcome after conditioning on multiple related variables. The weak conditional dependence observed here may therefore indicate that much of the statistical information shared between uric acid and the composite risk count is also represented by other metabolic and renal measurements. Nevertheless, this interpretation does not exclude biologically relevant effects of uric acid, nor does it resolve the sex-specific associations^23^, which were not directly examined in the present analysis. More generally, directed F-CODEC dependencies represent asymmetric conditional information gain rather than established causal directions. Although genuine causal relationships may generate such statistical dependencies under appropriate conditions, information gain alone cannot distinguish causal effects from confounding, selection effects, or other sources of association.

Taken together, the synthetic and empirical analyses suggest that qualitative diagnosis of predictor-response relationships can provide information that complements conventional variable-importance rankings and model-based explanations. A common finding across the lake and cardiovascular datasets was that associations with response values and associations with response dispersion did not necessarily coincide, emphasizing the value of examining multiple aspects of the response distribution^25^. At the same time, the two applications revealed markedly different conditional-dependence structures. The lake data exhibited relatively weak individual dependencies within a network of interconnected environmental variables, whereas the cardiovascular dataset showed strong dependencies associated with the explicit construction of a threshold-based composite outcome. These contrasting results illustrate both the flexibility of the diagnostic framework and the importance of interpreting its outputs in relation to the underlying data-generating and measurement processes. By identifying predictors associated with monotonic shifts, nonlinear patterns, or changes in dispersion, the framework may help researchers select appropriate transformations, identify candidates for interaction or subgroup analyses, and determine when modeling conditional variability is more informative than focusing exclusively on mean responses^25^. Such applications could be useful in environmental monitoring, ecological research, biomedical risk assessment, agricultural science, and other fields involving complex multivariate data. Nevertheless, the proposed metrics remain exploratory statistical diagnostics, and their interpretation depends on the choice of conditioning variables, the accuracy of forest-weights-based estimation, and the characteristics of the response distribution. Directed conditional-dependence networks likewise provide hypotheses about statistical organization rather than definitive evidence of causal mechanisms. Future work should therefore evaluate the framework against established interpretation and dependence measures, examine its sensitivity to interactions and correlated predictors, and assess its performance across continuous, discrete, and mixed response distributions. Rather than replacing predictive modeling or causal inference, the proposed approach offers a complementary step toward data analysis that asks not only which variables matter, but also how their associations with the response are expressed.

## RESOURCE AVAILABILITY

### Lead contact

Further information and requests for resources and code should be directed to and will be fulfilled by the lead contact, Shigeki Kishi.

### Materials availability

This study did not generate new unique physical reagents or biological materials.

## Data and code availability

### Data

The lake water-quality dataset (LCA and environmental covariates) and the southeastern China cardiometabolic cohort dataset (SUA_CVDs_risk_factors.csv, derived from Luo et al., 2023) analyzed in this study are publicly available from their respective original repositories/publications, and the synthetic datasets generated in this study can be reproduced using the provided scripts.

### Code

All R scripts used to compute the four diagnostic metrics (*T_n_*,*S_n_*, Spread *T_n_*, and Spread *S_n_*), construct the F-CODEC conditional-dependence matrices and directed graphs, and generate the figures are deposited at Zenodo (https://doi.org/10.5281/zenodo.25315298) and will be made publicly available upon publication.

### Additional information

Any additional information required to reanalyze the data reported in this paper is available from the lead contact upon request.

## ACKNOWLEDGMENTS

I thank the creators and maintainers of the publicly available lake water-quality dataset and the southeastern China cohort dataset used in this study.

## AUTHOR CONTRIBUTIONS

S.K. conceived the study, developed the methodology and code, performed the data analyses, created the figures, and wrote the manuscript. This study was supported by the Japan Society for the Promotion of Science (JSPS) KAKENHI [JP23751015, JP26K09087]

## DECLARATION OF GENERATIVE AI AND AI-ASSISTED TECHNOLOGIES IN THE MANUSCRIPT PREPARATION PROCESS

During the preparation of this work, the author used generative AI tools (Gemini) to assist with drafting and refining manuscript text, organizing analytical workflows and code, formatting sections to align with the *iScience* structure, and checking consistency across the text. After using these tools, the author reviewed, tested, and edited all code and content and takes full responsibility for the content of the publication.

## STAR★METHODS

### KEY RESOURCES TABLE

| **REAGENT or RESOURCE** | **SOURCE** | **IDENTIFIER** |
|---|---|---|
| **Deposited data** |  |  |
| U.S. lake water-quality dataset | Brehob et al. 21,22 | https://doi.org/10.23719/1529835 |
| Southeastern China cardiovascular risk cohort dataset | Luo et al. 23,24 | https://doi.org/10.5061/dryad.z08kprrk1 |
| Custom R scripts and synthetic data generation code | This paper | [DOI / URL XXXXX] |
| **Software and algorithms** |  |  |
| R statistical computing environment (v4.6) | R Core Team 32 | https://www.R-project.org/ |
| grf (Generalized Random Forests) | Athey et al. 17; Tibshirani et al. 26 | https://doi.org/10.32614/CRAN.package.grf |
| tidyverse | Wickham et al. 33 | https://doi.org/10.21105/joss.01686 |
| Matrix | Bates et al. 34 | https://doi.org/10.32614/CRAN.package.matrix |
| cowplot | Wilke 35 | https://doi.org/10.32614/CRAN.package.cowplot |
| patchwork | Pedersen 36 | https://doi.org/10.32614/CRAN.package.patchwork |
| future | Bengtsson 37 | https://doi.org/10.32614/RJ-2021-048 |
| furrr | Vaughan et al. 38 | https://doi.org/10.32614/CRAN.package.furrr |

#### Overview of the diagnostic framework

I developed a forest-weighted diagnostic framework to characterize how individual explanatory variables are associated with a response in multivariate datasets. The framework combines four complementary statistics, denoted *T_n_*, *S_n_*, Spread *T_n_*, and Spread *S_n_*, to distinguish associations involving response values from those involving response dispersion. Within each category, *T_n_*-based statistics quantify general conditional dependence, whereas *S_n_*-based statistics characterize monotonic rank associations. The four statistics then provide a diagnostic profile of each predictor rather than reducing its relationship with the response to a single importance score.

Let *Y* denote the response variable, *X* the explanatory variable of interest, and *Z* the set of remaining explanatory variables. For each predictor *X*, all four statistics were calculated after conditioning on *Z*. The analysis consisted of three main steps: estimating adaptive forest weights, calculating the four diagnostic statistics, and evaluating their statistical significance using analytical approximations. The framework was first examined using synthetic datasets with known response structures and subsequently applied to lake water-quality and cardiovascular risk datasets.

#### Forest-weighted conditional dependence coefficient (*T_n_*)

The *T_n_* statistic was designed to quantify the additional conditional dependence between an explanatory variable *X* and a response *Y* after accounting for a set of conditioning variables *Z*. The statistic builds on the general concept of the conditional dependence coefficient (CODEC)^14^, but replaces conventional nearest-neighbor relationships with adaptive similarity weights derived from regression forests^17^. A regression forest partitions the predictor space into groups of observations with similar response characteristics. Observations that frequently belong to the same terminal nodes receive relatively large similarity weights, whereas observations that rarely share terminal nodes receive smaller weights^17,18^. These weights provide a data-adaptive representation of local neighborhoods, allowing similarity to reflect potentially nonlinear and heterogeneous relationships among predictors^18^.

For a dataset containing *n* observations, I denote the forest-derived similarity weight assigned to observation *j* when evaluating observation *i* by *w*. Collecting these weights for all observation pairs produces an *n* × *n* forest-weight matrix. Each row of this matrix describes the relative contribution of other observations to the local neighborhood of a given observation. In the present implementation, forest weights were obtained using the regression_forest and get_forest_weights functions in the R package grf^26^. Each forest contained 200 trees, with a minimum node size of 15. Self-weights were set to zero, and the largest 20% of positive weights were retained for each observation. The retained weights were subsequently normalized so that their sum equaled one.

To evaluate the additional dependence contributed by *X*, two regression forests were fitted. The first used only the conditioning variables *Z*, whereas the second used both *X* and *Z*. Both forests were trained to predict the normalized ranks of *Y*, defined as below.

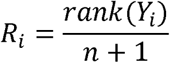

Tied observations were assigned average ranks.

The resulting forest weights are denoted *w*□□□ and *w*□□□□, respectively. For each observation *i*, I calculated the forest-weighted mean absolute difference between its response rank and the response ranks of neighboring observations:

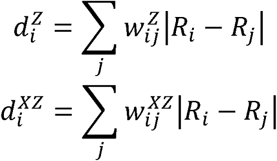

These quantities represent the local dispersion of response ranks within neighborhoods defined by *Z* alone and by *X* together with *Z*, respectively. The corresponding average distances across all observations were calculated as below.

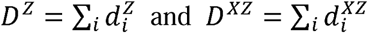

The forest-weighted conditional dependence statistic was then defined as below.

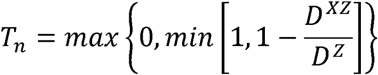

When *D*^Z^ was zero or could not be evaluated, *T_n_* was assigned a value of zero. Under this definition, *T_n_* measures the relative reduction in forest-weighted response-rank distance obtained by adding *X* to the conditioning variables *Z*. Larger values indicate greater additional conditional dependence of *Y* on *X* after accounting for *Z*. When no conditioning variables were present, the baseline distance was calculated from all pairwise absolute differences in normalized response ranks, and the forest-weighted distance was obtained using *X* alone^14,16,27^. This formulation allows *T_n_* to respond to a broad range of conditional relationships, including monotonic and non-monotonic associations, without specifying a parametric response function.

#### Construction of forest similarity weights

Forest weights were obtained using the regression_forest and get_forest_weights functions in the R package grf^17,26^. Unless otherwise specified, each forest contained 200 trees, with a minimum node size of 15. Forests were fitted using a single computational thread.

For the four diagnostic statistics, the diagonal elements of the forest-weight matrix were set to zero to exclude self-comparisons. For each observation, positive forest weights were then sorted in descending order, and the largest 20% of nonzero weights were retained. The retained weights were normalized to sum to one. This procedure produced a sparse, observation-specific neighborhood representation, emphasizing observations assigned relatively high similarity by the forest.

The weights were calculated separately for the conditioning model based on *Z* and the augmented model based on *X* and *Z*. Although self-weights were excluded from the resulting matrices, the procedure should not be interpreted as a fully cross-fitted estimator. The regression forests were trained on the available analysis sample, and the exclusion of diagonal weights does not eliminate all possible effects of in-sample forest estimation.

#### Conditional rank association coefficient (*S_n_*)

To complement the general dependence statistic *T_n_*, I defined *S_n_* as a measure of conditional monotonic rank association. Rather than residualizing marginal ranks using linear regression, I estimated the conditional distributions of *X* and *Y* given *Z* using forest-weighted mid-distribution functions^25,28^.

For a variable *V*, its conditional mid-distribution value at observation *i* was estimated as

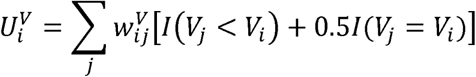

where I(·) is the indicator function and *w*^V^□□ represents forest similarity weights estimated using *Z* to predict the normalized ranks of *V*. Separate forests were used for *X* and *Y*. The mid-distribution formulation assigns half of the probability mass at tied observations and is therefore applicable to both continuous and discrete variables ^28^. The conditional rank association statistic was defined as

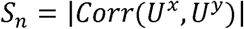

where *Corr* denotes the Pearson product moment correlation coefficient. The absolute value was used because the primary objective was to quantify the strength of association irrespective of its direction. *S_n_* takes values between zero and one. Larger values indicate stronger linear association between the estimated conditional rank variables, corresponding to a Spearman-type measure of conditional monotonic association^29,30^.

Unlike *T_n_*, which is designed to respond to general conditional dependence, *S_n_* is primarily sensitive to associations that retain a consistent direction in conditional rank space. Consequently, symmetric non-monotonic relationships may produce relatively small *S_n_* values despite exhibiting substantial general dependence. Importantly, *S_n_* does not directly quantify linearity on the original measurement scale. Monotonic nonlinear transformations can preserve rank relationships and therefore yield high *S_n_* values. When *Z* was absent, normalized marginal ranks were used instead of forest-estimated conditional mid-distribution values.

#### Dispersion-based diagnostic statistics

To characterize predictor-associated changes in response dispersion, I constructed two additional statistics, Spread *T_n_* and Spread *S_n_*. First, the conditional mean of *Y* was estimated using a regression forest fitted with *X* and *Z* as predictors^17,26^.

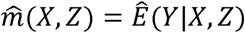

The forest contained 200 trees and used a minimum node size of 15. Predictions were obtained using the forest prediction procedure implemented in grf.

For each observation, I calculated the absolute residual.

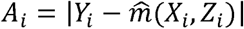

This residual magnitude was used as an operational measure of response dispersion after accounting for the estimated conditional mean.

##### Spread *T_n_*

Spread Tn was calculated by applying the same forest-weighted conditional dependence procedure used for *T_n_*, but replacing the original response *Y* with *A*^28^. Thus,

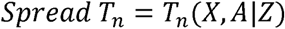

Larger values indicate stronger additional conditional dependence between *X* and the magnitude of the residual response variation^29^. Because the statistic is based on absolute residuals, it is sensitive to changes in conditional residual magnitude, which may arise from heteroscedasticity or other changes in the conditional response distribution.

It should not be interpreted as a direct estimator of conditional variance.

##### Spread *S_n_*

Spread *S_n_* was defined using the conditional mid-distribution values of *X* and *A*.

Let

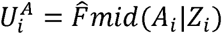

denote the forest-weighted conditional mid-distribution value of the absolute residual. Spread Sn was then calculated as follow.

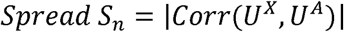

This statistic measures the strength of monotonic conditional rank association between *X* and the magnitude of residual variation. The four statistics therefore share a common structure: *T_n_* and *S_n_* characterize dependence involving the original response, whereas Spread *T_n_* and Spread *S_n_* characterize dependence involving absolute residual magnitude. The spread statistics are intended to identify predictor-associated changes in dispersion after adjustment for the estimated conditional mean. However, their values may also be affected by the accuracy of conditional mean estimation and by distributional characteristics of the response, particularly for discrete or bounded outcomes.

### Statistical inference

Statistical significance was evaluated using analytical approximations implemented in the R analysis pipeline. For *T_n_* and Spread *T_n_*, the approximate standard error was following the asymptotic null variance of Chatterjee’s rank correlation with the rank-space conditioning adjustment introduced in F-CODEC^14,27,31^.

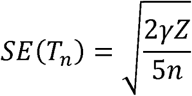

Here, *n* denotes the analysis sample size and *γZ* is an adjustment factor based on the extent to which the conditioning variables explain the response ranks. Specifically,

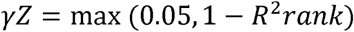

where *R*^2^ rank is the coefficient of determination from a linear regression of response ranks on the ranks of the conditioning variables. When no conditioning variables were present, *γZ* was set to one. A one-sided normal approximation was used to calculate the *p*-value:

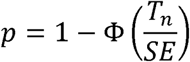

where Φ denotes the standard normal cumulative distribution function. The same procedure was applied to Spread *T_n_*, using absolute residual magnitudes as the response. For *S_n_* and Spread *S_n_*, significance was assessed using a correlation-based *t* approximation. For an observed statistic *r*, the test statistic was

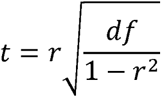

with

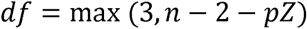

where *pZ* is the number of conditioning variables. Two-sided *p*-values were obtained from the Student’s *t* distribution. For the four diagnostic statistics, nominal significance was evaluated at *p* < 0.05, with *p* < 0.01 and *p* < 0.001 used to indicate stronger statistical evidence.

These procedures represent analytical approximations used in the present implementation. Their calibration for forest-weighted dependence statistics and estimated conditional rank variables has not yet been established. Accordingly, simulation-based assessments of empirical Type I error rates and statistical power were evaluated in supplementary validation analyses (Supplementary Sections S1 and S2).

### Synthetic data generation

I first evaluated the diagnostic framework using synthetic datasets representing five canonical predictor-response relationships: linear, curved, monotonic dispersion, symmetric dispersion, and noise. For each synthetic dataset, *n* = 1,200 observations were generated. The explanatory variable *X* was sampled from a uniform distribution over [−2, 2]. The five response models were defined as follows.

#### Linear

*Y* = 1.2*X* + *ε*, with *ε* following *N*(0, 0.25²).

#### Curve

*Y* = 1.6*X*² + *ε*, with *ε* following *N*(0, 0.25²).

#### Spread

*Y* = σ(*X*)*ε*, where *ε* follows *N*(0,1) and

σ(*X*) = 0.10 + 1.80(*X* + 2)/4.

#### Butterfly

*Y* = σ(*X*)*ε*, where *ε* follows *N*(0,1) and

*σ*(*X*) = 0.10 + 1.80(*X*/2)².

#### Noise

*Y* = *ε*, with *ε* following *N*(0,1).

These models were designed to separate changes in conditional response location from changes in conditional dispersion. The Linear and Curve models represented changes in response values, whereas the Spread and Butterfly models represented heteroscedastic relationships with different symmetry properties. The Noise model provided a null reference without predictor-response dependence. The four diagnostic statistics were calculated for each synthetic relationship.

To examine the behavior of the metrics under multivariate conditioning, I additionally generated two-predictor datasets combining different response structures. The component models included linear, monotonic dispersion, quadratic, and noise responses. Each predictor was diagnosed while conditioning on the other predictor.

These experiments were used to evaluate whether the characteristic responses of the four metrics were preserved when multiple explanatory variables contributed to the same outcome.

#### Lake water-quality dataset

I applied the framework to the publicly available lake water-quality dataset associated with^21,22^. The response variable was the log-transformed chlorophyll-a concentration, denoted LCA (original column: logchl_A). Because the base of the logarithmic transformation was not explicitly identified in the available data dictionary, the transformed response was used directly without additional transformation. Six environmental predictors were selected:

TotalInput (original: Total Input), representing annual total phosphorus input to the watershed;
AgSoilErod (original: AgKffactWs), representing agricultural soil erodibility;
LST (original: LST_YrMean), representing annual mean land surface temperature;
NAPI, representing net anthropogenic phosphorus input;
ForestWet (original: PctWdWet2011Ws), representing woody wetland cover;
AtmoPdep (original: Atmo_Pdep_2002), representing atmospheric phosphorus deposition.

These variables were selected based on data completeness and their coverage of different environmental domains, including watershed nutrient inputs, soil characteristics, climatic conditions, land cover, and atmospheric deposition. Predictor variability and intercorrelations were not used as formal exclusion criteria. The original dataset contained 2,226 observations. After excluding 131 observations with invalid chlorophyll-a values, 2,095 complete observations remained. To reduce computational demands, 2,000 observations were randomly selected using a fixed random seed. For each environmental predictor, the four diagnostic statistics were calculated while conditioning on the other five predictors. In addition, forest-weighted response curves and dispersion bands were generated to visualize the observed predictor-response relationships. A directed conditional-dependence network was also constructed to examine additional conditional dependencies among the environmental variables and chlorophyll-a concentration.

### Cardiovascular risk dataset

The framework was further applied to the publicly available cardiovascular risk-related cohort dataset analyzed by^23,24^. The original dataset contained 25,744 measurement records from 6,119 individuals. Because repeated measurements were available for some participants, only the latest available observation for each individual was retained. This produced a dataset containing one observation per participant. A composite cardiovascular risk count was constructed from three binary risk indicators: hypertension, hyperglycemia, and dyslipidemia. In the original dataset, a value of 2 indicated the presence of each condition. The composite score was defined as follow.

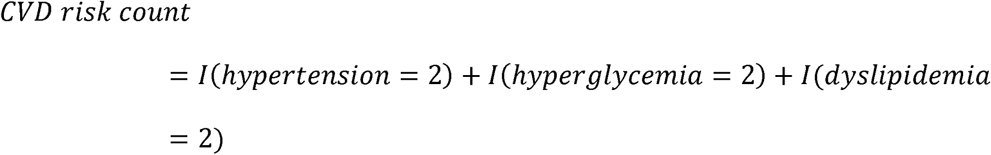

The resulting outcome was an ordinal count ranging from zero to three. Six representative predictors were selected for the four-metric analysis: systolic blood pressure (SBP), fasting blood glucose (FBG), total cholesterol (TC), diastolic blood pressure (DBP), body mass index (BMI), and age. To reduce computational demands, a random sample of up to 3,000 participants was used for the diagnostic analysis. For each predictor, *T_n_*, *S_n_*, Spread *T_n_*, and Spread *S_n_* were calculated while conditioning on the remaining five predictors.

Forest-weighted response curves and dispersion bands were also generated. For the directed conditional-dependence network analysis, a separate sample of 2,000 participants was selected. The network included age, sex, BMI, SBP, DBP, FBG, TC, creatinine, estimated glomerular filtration rate, uric acid, and the composite cardiovascular risk count. Because the composite outcome was constructed directly from several clinical risk indicators, associations involving these variables were interpreted in relation to the definition of the outcome rather than as independent evidence of cardiovascular disease mechanisms.

### Directed conditional-dependence network analysis

To examine multivariate dependency structures, I extended the F-CODEC analysis to ordered pairs of variables^16^. For each candidate directed relationship *X* → *Y*, the remaining variables were used as the conditioning set *Z*. The corresponding F-CODEC statistic quantified the additional conditional dependence of *Y* on *X* after accounting for *Z*. This quantity was interpreted as *additional conditional dependence* rather than Shannon information gain or a causal effect. The network analysis used a forest-weighted dependence estimator with 400 trees and a minimum node size of 15. For each candidate relationship, the observed statistic was compared with an analytical significance threshold. To account for multiple candidate edges, Bonferroni correction was applied using a family-wise significance level of 0.05. Candidate edges passing the corrected threshold were ordered by decreasing F-CODEC value. When both *X* → *Y* and *Y* → *X* were significant, only the direction with the larger statistic was retained. For the cardiovascular network, candidate edges directed toward age or sex were excluded by design. The resulting networks were visualized using directed edges, with edge direction representing the asymmetric additional conditional dependence estimated by F-CODEC. These networks were not interpreted as causal graphs. In particular, the direction of an edge did not establish the direction of an underlying causal mechanism.

Furthermore, the reciprocal-edge filtering procedure did not impose global acyclicity. Accordingly, the resulting graphs were described as directed conditional-dependence networks rather than directed acyclic graphs.

### Computational implementation

All analyses were implemented in R^32^. Regression forests and forest similarity weights were calculated using the grf package^26^. Data processing and visualization were performed using packages including tidyverse^33^, Matrix^34^, cowplot^35^, and patchwork^36^. Parallel computations used the future^37^ and furrr^38^ packages. Random seeds were specified to support reproducibility. The main diagnostic analyses used forests containing 200 trees, a minimum node size of 15, and a sparse-neighborhood retention proportion of 20%. The network analyses used 400-tree forests. The R scripts used to generate the diagnostic statistics, figures, and network visualizations will be made available with the associated research materials.

