## Supplementary figures S1-S4 for "Beyond importance scores: A simple forest-weighted diagnostic framework for classifying response modes, dispersion, and directed dependencies"

**Author:** Shigeki Kishi

Research Center for Agricultural Information Technology, National Agriculture and Food Research Organization, 1–31–1, Kan-non-dai, Tsukuba, Ibaraki, Japan

**Overview of Supplementary Analyses**

This Supplementary Information provides additional simulation and empirical validation supporting the main manuscript:

- **Section S1:** Empirical Type I error rate calibration under independence (unconditional and covariate-conditioned null regimes across sample sizes)
- **Section S2:** Statistical power and sensitivity to noise level and sample size across canonical response and dispersion regimes
- **Section S3:** Benchmark comparison of the four diagnostic metrics (Tn, Sn, Spread Tn, Spread Sn) against permutation feature importance (PFI), mean absolute SHAP values, and partial Spearman correlation on synthetic and empirical datasets
- **Section S4:** Sensitivity of the diagnostic metrics to random forest and neighborhood hyperparameters (num.trees, min.node.size, and top_k_prop)

**Section S1. Empirical Type I Error Rate under Independence**

To verify that the analytical significance tests for the four diagnostic metrics (*T_n_*, *S_n_*, Spread *T_n_*, and Spread *S_n_*) maintain nominal calibration under independence ($X\perp\perp Y\mid Z$), we conducted a Monte Carlo simulation across four null regimes and three sample sizes ($n\in\left\{ 200,500,1200 \right\}$, 500 replicates per setting at nominal $\alpha=0.05$):

- **Unconditional continuous null (Null_NoCond_ContY):** Independent uniform predictor $X\sim\mathrm{Uniform}\left( -2,2 \right)$ and standard normal response $Y\sim\mathcal{N}\left( 0,1 \right)$ without conditioning covariates.
- **Unconditional ordinal null (Null_NoCond_OrdY):** Independent predictor $X$ paired with a discrete four-level ordinal response derived by thresholding a standard normal latent variable to evaluate behavior under discreteness and ties.
- **Independent conditioning null (Null_CondZ2_IndepZ):** Conditioning on two covariates $\left( Z_{1},Z_{2} \right)$ generated independently of $\left( X,Y \right)$.
- **Outcome-associated conditioning null (Null_CondZ2_CorrZ):** Conditioning on $\left( Z_{1},Z_{2} \right)$ that influence $Y$ ($Y=0.8Z_{1}-0.5Z_{2}+\varepsilon$), while $X$ remains independent of both $Y$ and $Z$.

Across continuous and covariate-conditioned null settings, empirical rejection rates for *T_n_*, *S_n_*, Spread *T_n_*, and Spread *S_n_* remain close to the nominal 0.05 level as sample size increases, with minor deviations attributable to finite-sample forest smoothing and residual estimation variance on discrete or conditioned targets. In particular, for the discrete four-level ordinal response (Null_NoCond_OrdY), the limited set of attainable values and residual magnitudes can bias rank-based dispersion and neighborhood-weight approximations as sample size grows, resulting in elevated rejection for Spread *T_n_* (Figure S1).

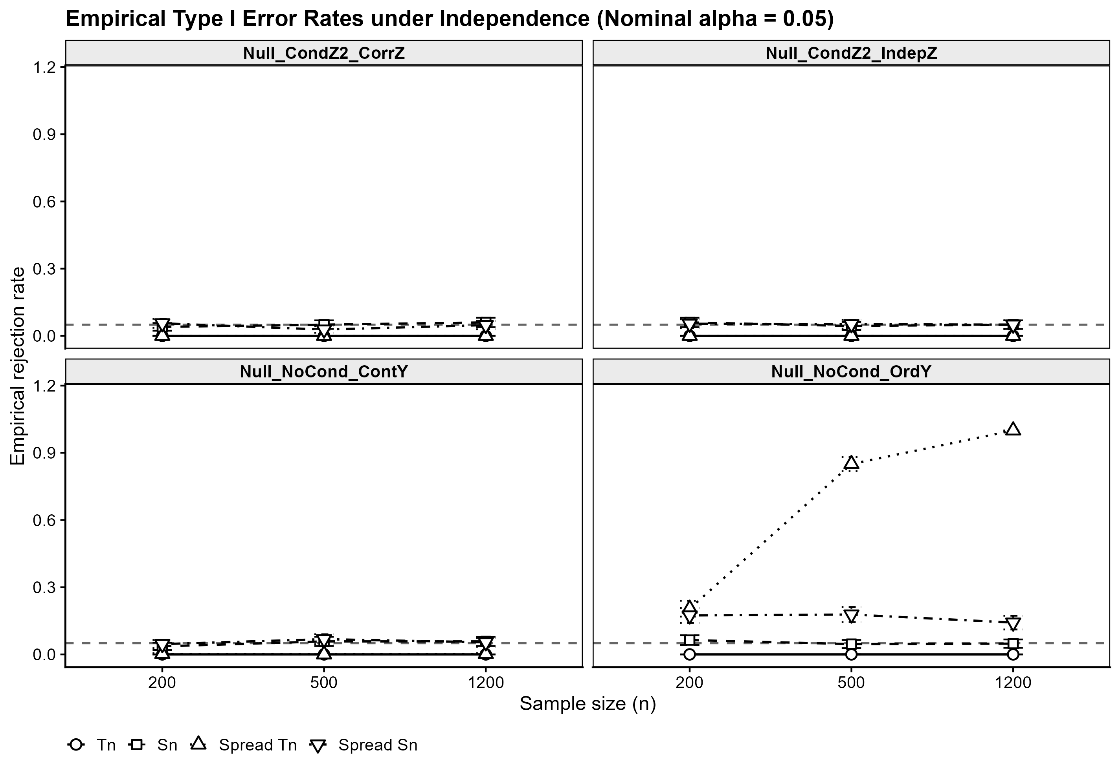

**Figure S1.** **Empirical Type I error rates of the four diagnostic metrics under independence across sample sizes and null regimes.** Empirical rejection rates at nominal significance level $\alpha=0.05$ are shown across sample sizes ($n\in\left\{ 200,500,1200 \right\}$; 500 Monte Carlo replicates per setting) for four rank-based metrics (*T_n_*_,_ *S_n_*, Spread *T_n_*, and Spread *S_n_*) under four null regimes: unconditional continuous response (Null_NoCond_ContY), unconditional four-level ordinal response (Null_NoCond_OrdY), conditioning on two independent covariates (Null_CondZ2_IndepZ), and conditioning on two covariates associated with the response while independent of the predictor (Null_CondZ2_CorrZ). Points indicate mean empirical rejection rates, error bars denote 95% Monte Carlo confidence intervals ($\pm1.96\times\mathrm{SE}$), and the horizontal dashed line indicates the nominal $\alpha=0.05$ threshold.

**Section S2. Statistical Power and Noise Sensitivity across Regimes**

To evaluate detection power and robustness to observation noise and sample size, we simulated five canonical regimes across three sample sizes ($n\in\left\{ 250,600,1200 \right\}$) and three noise multipliers ($\text{noise\_mult}\in\left\{ 0.5,1.0,2.0 \right\}$) with 200 Monte Carlo replicates per condition at nominal $\alpha=0.05$:

- **Linear:** Monotonic linear mean shift with heteroscedastic-free additive Gaussian noise ($Y=1.2X+\varepsilon$, $\text{SD}\left( \varepsilon\right)=0.25\times\text{noise\_mult}$).
- **Curve:** Non-monotonic quadratic mean shift ($Y=1.6X^{2}+\varepsilon$, $\text{SD}\left( \varepsilon\right)=0.25\times\text{noise\_mult}$).
- **Spread:** Monotonic variance expansion along $X$ with zero mean shift ($\text{SD}\left( \varepsilon\right)=\left( 0.10+1.80U \right)\times\text{noise\_mult}$, where $U=\left( X+2 \right)/4$).
- **Butterfly:** Symmetric non-monotonic variance expansion toward both extremes of $X$ ($\text{SD}\left( \varepsilon\right)=\left( 0.10+1.80\left( X/2 \right)^{2} \right)\times\text{noise\_mult}$).
- **Noise:** Pure independent Gaussian noise ($\text{SD}\left( \varepsilon\right)=1.00\times\text{noise\_mult}$).

Across all tested noise multipliers and sample sizes, the primary diagnostic metrics for each structural mode maintain high detection rates—*T_n_* and *S_n_* in Linear, *T_n_* in Curve, Spread *T_n_* and Spread *S_n_* in Spread, and Spread *T_n_* in Butterfly—while rejection rates in the Noise regime remain near the nominal 0.05 level. Transient elevation of Spread *T_n_* under low noise and smaller or moderate sample sizes (such as Linear at $n=250$ or Curve at $n=600$) diminishes as noise multiplier or sample size increases, reflecting finite-sample forest step-approximation artifacts in residual magnitudes being masked or resolved. Meanwhile, Tn can also increase at larger sample sizes in Spread and Butterfly regimes because shifts in conditional spread alter local rank neighborhoods, reinforcing the value of evaluating *T_n_*, *S_n_*, Spread *T_n_*, and Spread *S_n_* jointly rather than in isolation (Figure S2).

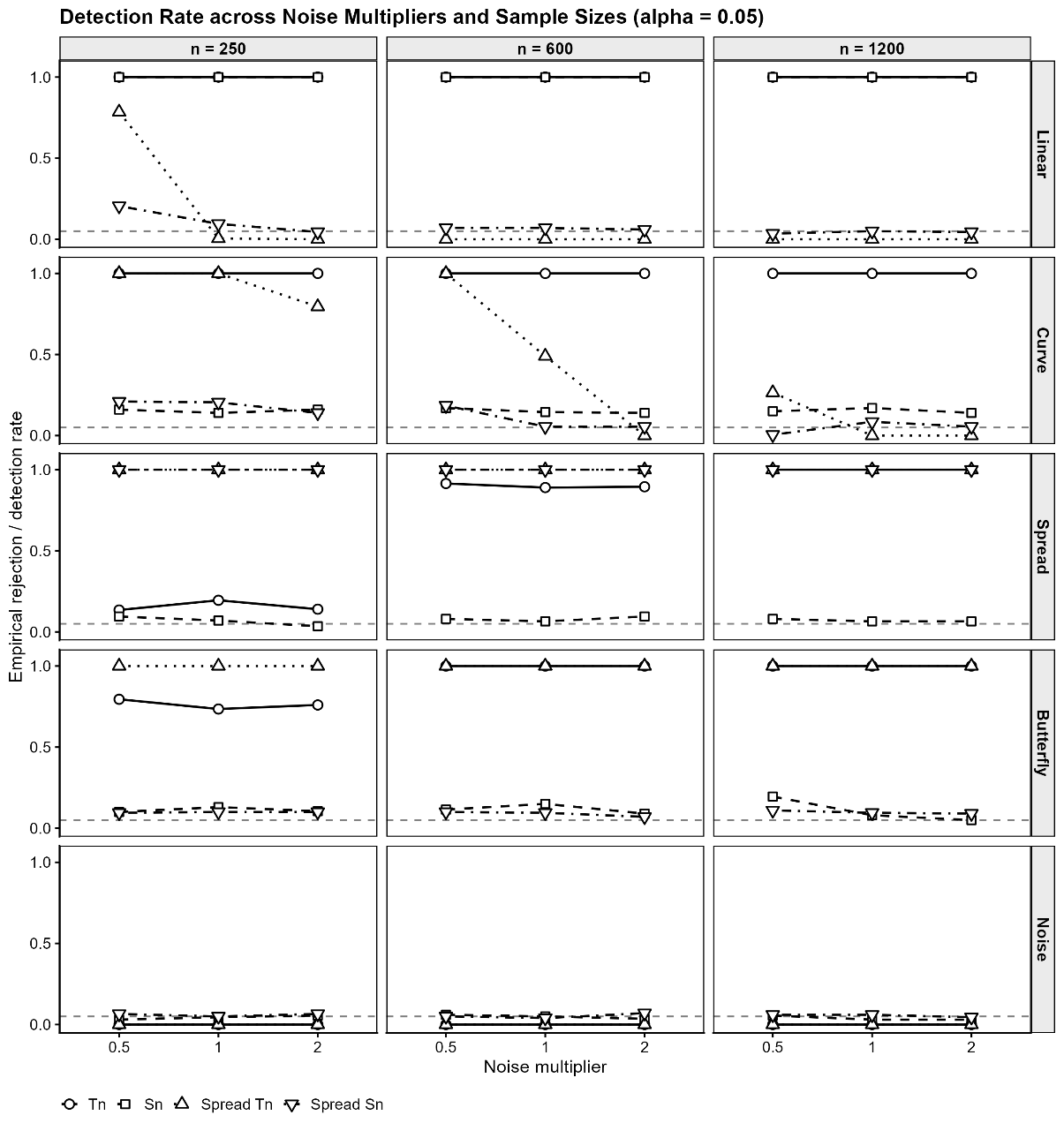

**Figure S2. Empirical detection rates of the four diagnostic metrics across noise multipliers, sample sizes, and synthetic regimes.** Empirical rejection (detection) rates at nominal significance level $\alpha=0.05$ are shown across noise multipliers ($\text{noise\_mult}\in\left\{ 0.5,1.0,2.0 \right\}$; 200 Monte Carlo replicates per setting) for *T_n_*, *S_n_*, Spread *T_n_*, and Spread *S_n_* across five regimes (Linear, Curve, Spread, Butterfly, and Noise) and three sample sizes ($n\in\left\{ 250,600,1200 \right\}$). The horizontal dashed line indicates the nominal $\alpha=0.05$ threshold.

**Section S3. Benchmark Comparison against PFI, SHAP, and Partial Spearman Correlation**

Conventional explainable-AI and association summaries—such as Permutation Feature Importance (PFI; out-of-bag RMSE increase), mean absolute SHAP values (mean |SHAP|), and absolute partial Spearman correlation (|Partial Spearman|)—compress a predictor's relationship with an outcome into a single scalar score or monotonic association. To evaluate how the four-metric diagnostic profile (*T_n_*, *S_n_*, Spread *T_n_*, and Spread *S_n_*) complements these standard baselines, we benchmarked all methods across four settings:

- **1-predictor synthetic regimes (**$n=1,200$**):** Linear, Curve, Spread, Butterfly, and Noise.
- **2-predictor mixed synthetic scenarios (**$n=1,200$**):** Pairs combining Linear, Spread, U-turn, and Noise while conditioning each predictor on the other.
- **U.S. lake water-quality dataset (**$n=2,000$**):** Log-transformed chlorophyll-a concentration (LCA; original column: logchl_A) evaluated across six representative predictors (TotalInput, AgSoilErod, LST, NAPI, ForestWet, and AtmoPdep) conditioned on the remaining five predictors.
- **Southeastern China cardiometabolic cohort (**$n=3,000$**):** Composite CVD risk count (cvd_risk_count, summing binary hypertension, hyperglycemia, and dyslipidemia indicators) evaluated across six clinical/demographic predictors (SBP, FBG, TC, DBP, BMI, and Age) conditioned on the remaining five predictors.

In the 1-predictor synthetic benchmark, Linear and Curve both yield high normalized PFI and mean |SHAP|, whereas |Partial Spearman| and Sn drop near zero under Curve because the quadratic relationship is non-monotonic. Conversely, in Spread and Butterfly, mean shifts are absent, so PFI, mean |SHAP|, and |Partial Spearman| remain near zero while Spread *T_n_* (and Spread *S_n_* under monotonic Spread) captures variance-level dependence. In the empirical cohorts, *T_n_* highlights core clinical contributors to the composite CVD risk index (SBP, TC, FBG, and DBP), whereas Spread *S_n_* detects dispersion-side signal such as BMI that shows negligible level-based PFI, mean |SHAP|, or partial Spearman rank correlation; in the lake dataset (LCA), the four conditional metrics—with LST standing out across level and dispersion indicators—distinguish response-level and dispersion-level structure from overall predictive importance (PFI and mean |SHAP|) across watershed and thermal variables (Figure S3a and S3b).

**(a)**

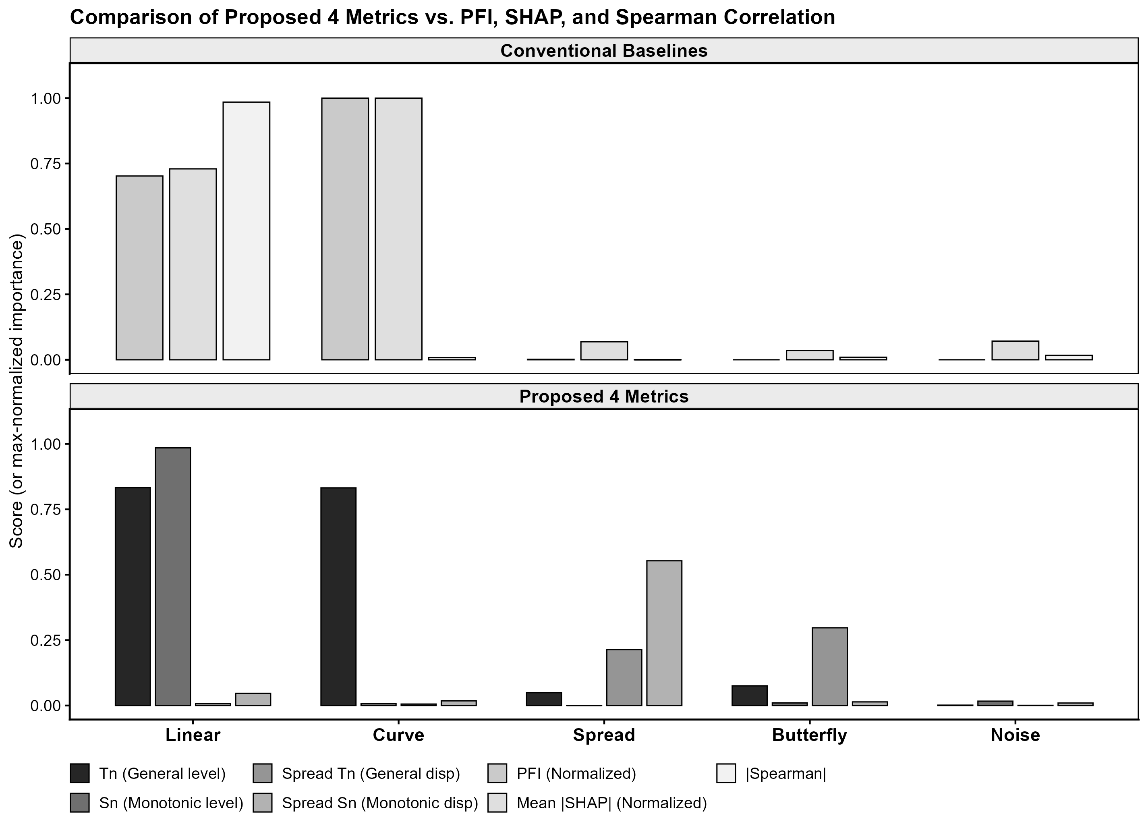

**(b)**

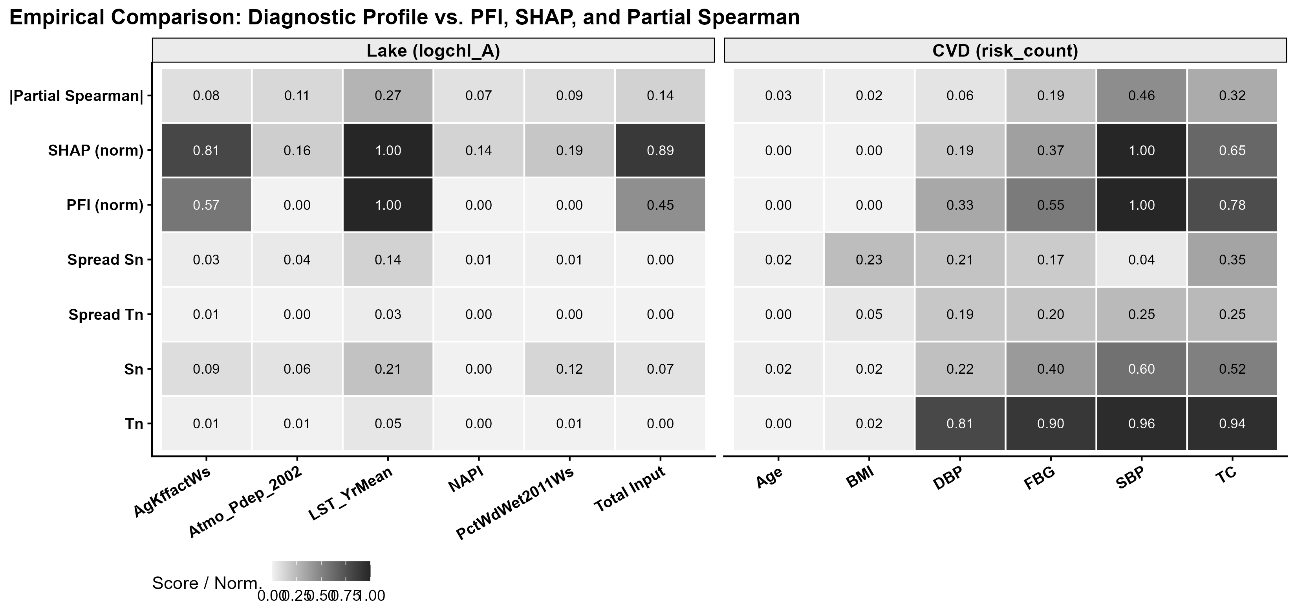

**Figure S3a. Benchmark comparison of the four proposed metrics against PFI, mean |SHAP|, and Spearman correlation on 1-predictor synthetic regimes.**

Comparison across five canonical 1-predictor regimes (Linear, Curve, Spread, Butterfly, and Noise; $n=1,200$) between the proposed four diagnostic metrics (*T_n_*, *S_n_*, Spread *T_n_*, and Spread *S_n_*) and conventional baselines (max-normalized OOB PFI RMSE increase, max-normalized mean |SHAP|, and absolute Spearman rank correlation |Spearman|).

**Figure S3b. Empirical comparison of the diagnostic profile against PFI, mean |SHAP|, and partial Spearman correlation in the lake and CVD datasets.** Heatmaps comparing *T_n_*, *S_n_*, Spread *T_n_*, and Spread *S_n_* against max-normalized PFI (PFI (norm)), max-normalized mean |SHAP| (SHAP (norm)), and absolute partial Spearman correlation (|Partial Spearman|) for six predictors (TotalInput, AgSoilErod, LST, NAPI, ForestWet, and AtmoPdep) in the U.S. lake water-quality dataset (LCA, *n* = 2,000; left) and six predictors in the CVD risk cohort (cvd_risk_count, *n* = 3,000; right).

**Section S4. Hyperparameter Sensitivity Analysis**

To assess whether the diagnostic profiles (*T_n_*, *S_n_*, Spread *T_n_*, and Spread *S_n_*) depend sensitively on tuning choices in the random forest and neighborhood-weighting steps, we performed a one-at-a-time sensitivity analysis around the baseline configuration (num.trees = 200, min.node.size = 15, and top_k_prop = 0.20):

- **Number of trees (num.trees):** Varied across $\left\{ 100,200,400 \right\}$ while holding min.node.size = 15 and top_k_prop = 0.20 fixed.
- **Minimum leaf node size (min.node.size):** Varied across $\left\{ 5,15,30 \right\}$ while holding num.trees = 200 and top_k_prop = 0.20 fixed.
- **Sparse neighborhood proportion (top_k_prop):** Varied across $\left\{ 0.10,0.20,0.35 \right\}$ while holding num.trees = 200 and min.node.size = 15 fixed.

We evaluated stability on both the five 1-predictor synthetic regimes (Linear, Curve, Spread, Butterfly, and Noise; $n=1,200$) and representative empirical predictors (LST in the U.S. lake water-quality dataset with *n* = 2,000; SBP and BMI in the CVD risk cohort with *n* = 3,000).

Across all three hyperparameter axes, the diagnostic scores in the synthetic regimes remain nearly invariant, preserving the exact separation of response-level, dispersion-level, and null behavior. In the empirical datasets, the dominant metric hierarchy and overall signal profiles remain consistent across parameter settings, with only minor fluctuations where overall scores are near zero (such as CVD: BMI for level metrics or Lake: LST for level metrics). These results support using num.trees = 200, min.node.size = 15, and top_k_prop = 0.20 as a practical, well-calibrated default configuration (Figure S4a and S4b).

(a)

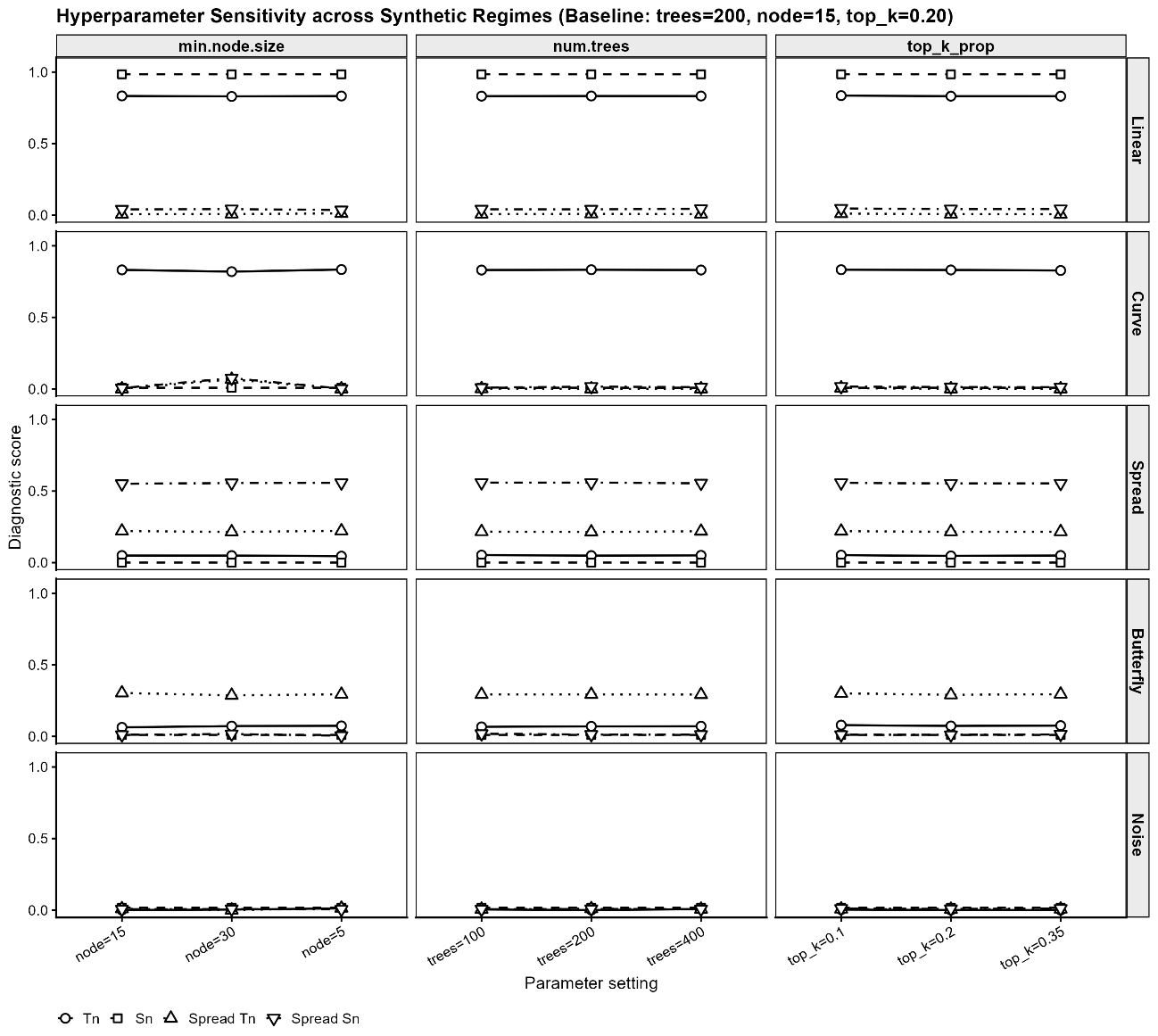

(b)

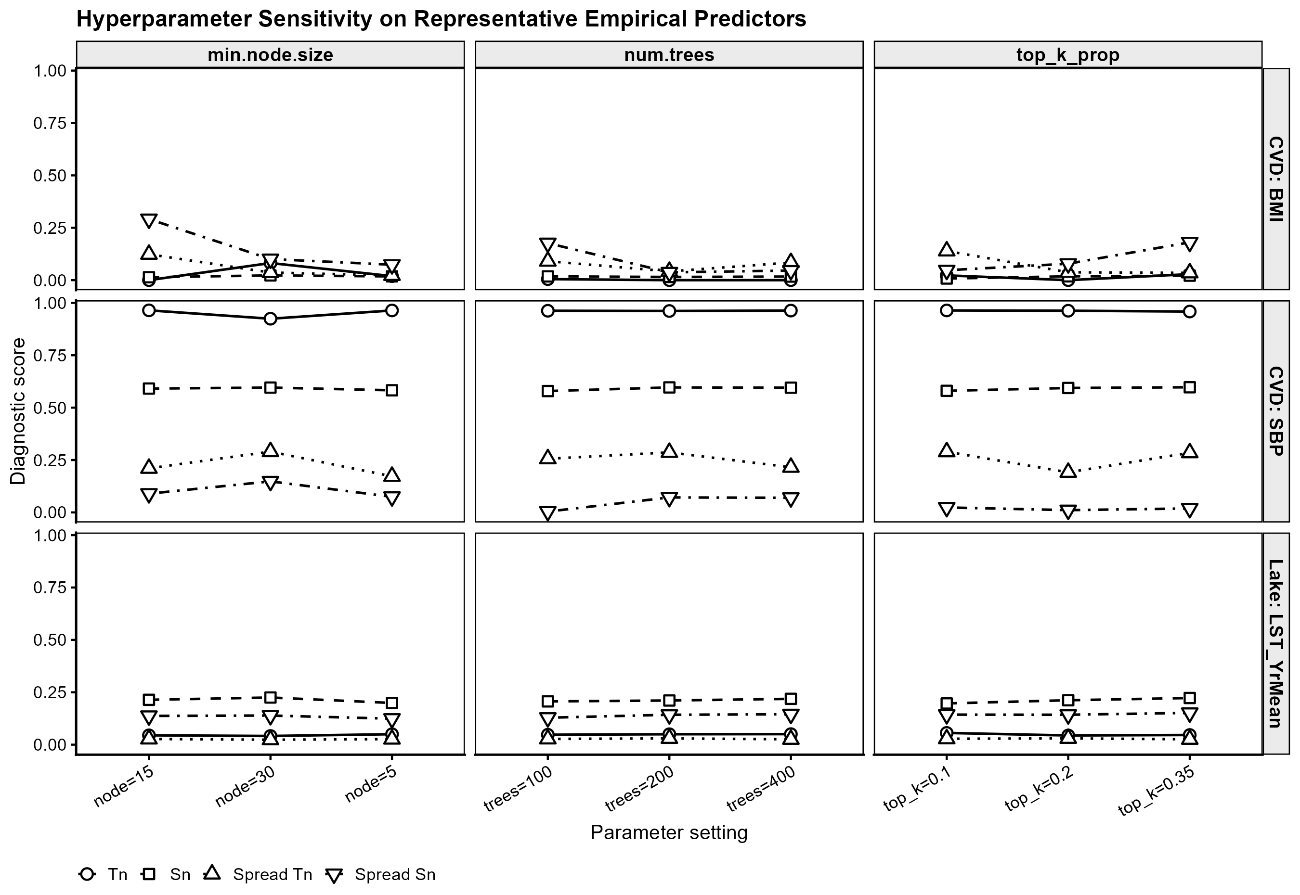

**Figure S4a. Hyperparameter sensitivity of the four diagnostic metrics across 1-predictor synthetic regimes.** One-at-a-time sensitivity of *T_n_*, *S_n_*, Spread *T_n_*, and Spread *S_n_* ($n=1,200$) across min.node.size ($\left\{ 5,15,30 \right\}$), num.trees ($\left\{ 100,200,400 \right\}$), and top_k_prop ($\left\{ 0.10,0.20,0.35 \right\}$) around the baseline (trees = 200, node = 15, top_k = 0.20) for five regimes (Linear, Curve, Spread, Butterfly, and Noise).

**Figure S4b. Hyperparameter sensitivity of the four diagnostic metrics on representative empirical predictors.** One-at-a-time sensitivity of *T_n_*, *S_n_*, Spread *T_n_*, and Spread *S_n_* across min.node.size (5, 15, 30), num.trees (100, 200, 400), and top_k_prop (0.10, 0.20, 0.35) for LST in the U.S. lake water-quality dataset (LCA, n = 2,000) and SBP and BMI in the CVD risk cohort (cvd_risk_count, *n* = 3,000).
